# Epithelial stem cells spatiotemporally orchestrate fibroblast remodeling and glial-axonal homing in tissue repair

**DOI:** 10.64898/2026.12.10.772980

**Authors:** Alain R. Bonny, Jim G. Castellanos, Rukhshona Babakhodjaeva, Elizabeth A. N. Thompson, S. Martina Parigi, Anita Gola, Hyejin Kim, Mia Kenworthy, Jesse S. S. Novak, Roland N. Fleming, Mark Abdelmassih, Chung Hon Shawn Cheuk, Michele L. Steinkamp, Grace Nahmiyas, Kristina Schaufele, Daud Lodin, Curtis Swanson, Lara Bennett, Kathryn E. Harris, Philip H. Chang, Elaine Fuchs

## Abstract

At the skin surface, the epidermis produces and maintains the body’s physical barrier. Following injury, epidermal repair must be coordinated with the underlying dermis rich in fibroblasts and sensory nerve endings. To understand how, we use ‘uLIPSTIC’, a powerful technology to spatiotemporally monitor direct interactions with epithelial stem cells during mobilization and repair. Adding single cell transcriptomics and functional genetics, we show that stem cells at the migrating wound front activate a multicellular signaling axis between stem cells, neighboring fibroblasts and axon-guiding Schwann cells. We demonstrate that GFRA1+ fibroblasts are recruited early to a GDNF+ re-epithelializing front, where they remodel the local extracellular matrix. As neo-epidermis forms, GFRA1+ Schwann cells come into contact, coupling repair with glial-neuronal re-innervation. Notably, these same markers and cell types appear in human wounds, opening new avenues for healing burn patients. Altogether, our findings provide a conceptual framework for how tissues couple disparate programs to ensure that fidelity and function are re-established in tandem.

## Introduction

To create, replenish and repair the body surface, the mammalian skin epithelium harbors reservoirs of self-renewing stem cells, which reside adjacent to the basement membrane separating the epithelium from dermis. During homeostasis, stem cells integrate signals from their neighbors (‘niche’) as instructive guides for making the right kind of differentiated tissue (epidermis, hair follicles, sebaceous glands), when to do so and how much tissue to make^1–3^. In turn, neighboring cells coordinate their behavior within the skin by receiving cues from their neighbors, including local epithelial stem cells. Homeostatic communication networks have been identified for epithelial stem cells and many different resident cell types including fibroblasts^4^, Langerhans cells^5^, resident T cells^6,7^, pre-adipocytes and myoblasts^8–10^, vasculature^11,12^, commensal microbiota^13^ and sensory neurons^14,15^. However, the complex crosstalk involved between the stem cells and their neighbors becomes daunting when considering that like other barrier epithelial organs, the skin has >50 different cell types.

Following injury, the resident locations of this multitude of cell types must be restored within the skin for it to return to homeostasis. Most studies to date have focused on wound repair after punch wounds where the full thickness of the skin has been removed, damaging virtually all the cell types within the wound bed. During the healing process, the wound-activated epidermal edge generates interleukin 24 (IL-24), stimulating receptors expressed by nearby cells, including not only epidermal stem cells but also fibroblasts, endothelial cells and circulating monocytes that enter the skin from the broken blood vessels^16^.

These studies with punch wounds have unearthed some of the molecular crosstalk involved in the repair process and underscore an important role for the epidermal stem cells in coordinating this process. However, to rapidly close puncture wounds mice typically use contraction, which not only minimizes the roles of epithelial stem cells in the repair process, but also causes substantial scarring and other gross disruptions of the tissue that could affect the cross-talk involved in the natural process of repair^17,18^. This strategy also overlooks the fact that the majority of self-repairing wounds in mammals are partial-thickness ones where only epidermis and upper dermis are lost during injury. In humans, repair of partial thickness wounds is tantamount to routine scrapes and scratches as well as to second-degree burns in clinical settings and to the natural repair that occurs after removing healthy epidermis and upper dermis for engraftment in third degree burn operations^19,20^.

Notably, partial thickness wounds leave intact hair follicle reservoirs of epithelial stem cells that reside along the basement membrane of these epidermal appendages (**Figure 1A**). As such, hair follicle stem cells underlying the denuded epidermis exit their niche and migrate into the wound bed, where they undergo a lineage switch to repair the missing tissue.^21,22^ Thereafter, these hair follicle-derived epidermal stem cells remain in their new niche, where they replenish and repair the skin barrier.^20,23^ Importantly, and in stark contrast to full-thickness wounds, once healing is complete after a partial-thickness wound, the skin is histologically and transcriptionally similar to its unwounded state, with minimal scarring and its complete repertoire of restored epithelial stem cell niches^17, 20^.

**Figure 1.**
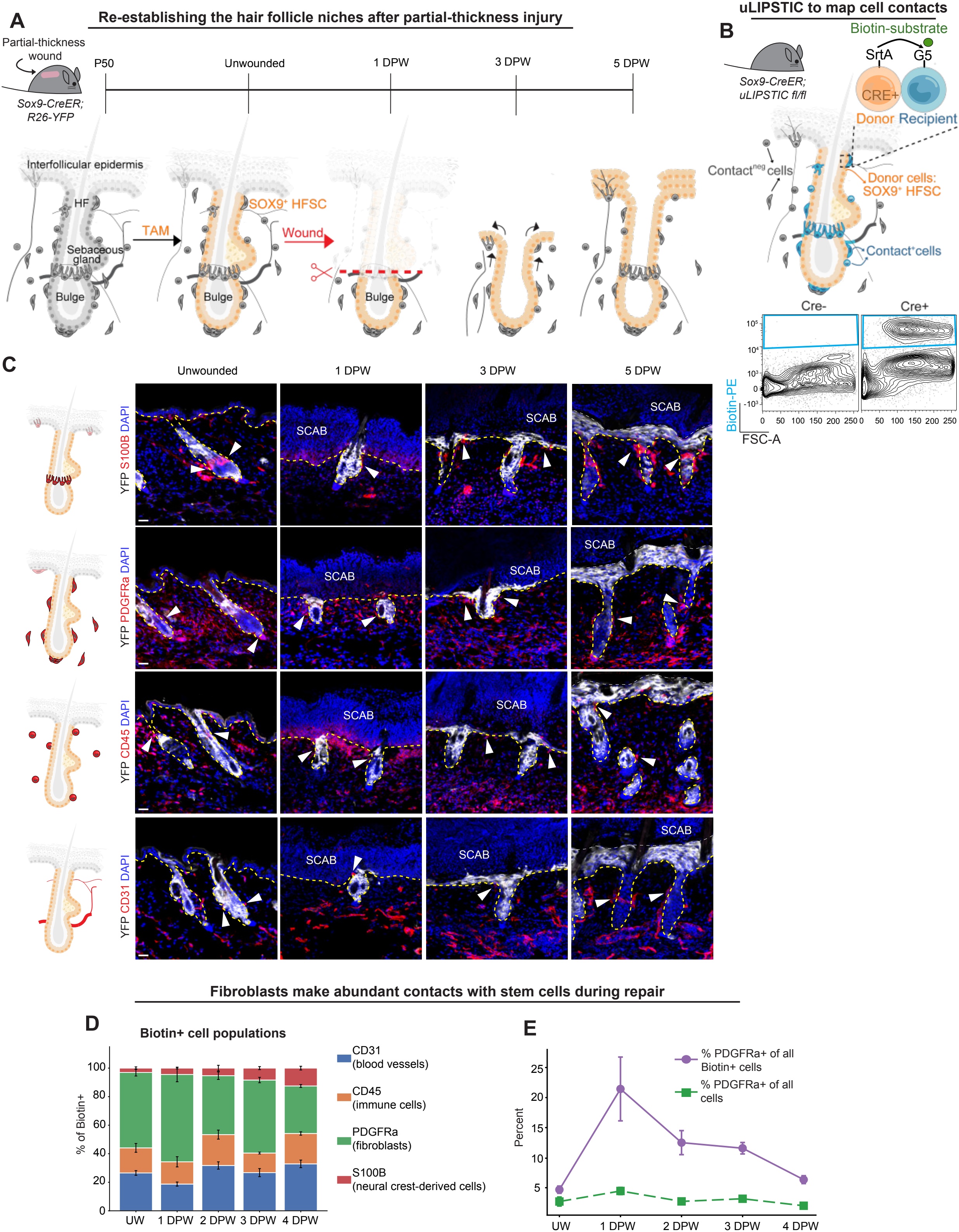
PDGFRa+ mesenchymal cells are enriched in the perifollicular niche during wound healing. **(A)** Top: Timeline of partial-thickness wound where the epidermis is removed leaving bulge hair follicle stem cells to regenerate the tissue over time. Bottom: Sox9-CreER; R26-YFP lineage trace schematic illustrating the ablation and subsequent re-establishment of the hair follicle niche. **(B)** Sox9-CreER; uLIPSTIC fl/fl (Sox9-uLIPSTIC) mouse model to map hair follicle stem cell contacts. Bottom: Example flow cytometry plot of Sox9-uLIPSTIC Cre-negative mouse versus a Cre-positive littermate. **(C)** Immunofluorescence was performed for S100B, PDGFRa, CD45, and CD31 on skin harvested at times after partial thickness wounding. White arrows highlight putative contacts with SOX9+ stem cells and progeny. Scale bar = 25 μm. **(D)** Stacked barplot of major cell types present in the tissue over wound healing. CD31 (endothelial, blue), CD45 (immune, orange), PDGFRa (fibroblasts, green), S100B (Schwann cells and melanocytes, red). Note: plot excludes other cell types unless denoted. N=3 mice per timepoint. **(E)** Plot of overall percent PDGFRa (dotted green line) and percent PDGFRa of Biotin+ cells (solid purple line) along wound healing experiment. Scale bar = 25 μm. N=3 mice per timepoint. Error bars represent standard error of the mean.

While moving to partial-thickness wounds adds clarity to and underscores the evolutionary conservation of mammalian epithelial stem cells in the repair process^16,24^, their global role in restoring skin to homeostasis is still only partially understood. CD80, a member of the B7 family of immune regulatory proteins is activated in the hair follicle stem cells as they migrate into the wound bed to re-epithelialize the epidermis. There, CD80 signals to regulatory T lymphocytes, generating a protective web around the re-epithelializing front to exclude neutrophils, otherwise poised to counter any infection that might arise before the epithelium has been closed^25^. IL-24 is similarly activated in these migrating stem cells, providing a mechanism for further orchestrating repair of the vasculature and dermal extracellular matrix^26^.

Two key missing pieces in this knowledge for the repair process of both punch and partial thickness wounds are how innervation is re-established following injury,^27^ and how reformation occurs for the specialized fibroblast compartments, e.g. those of the dermal sheath^28^ and the upper dermis^29^. The parallel demands in restoring damaged physical and sensory components of skin following injury suggest that the process may be delicately balanced so that both timely wound closure by the epidermis, and rapid re-sensitization by the axonal network in the skin are carried out in tandem.

To analyze the dynamics of specific epithelial stem cell interactions during the process of wound repair and their possible role in the restoration of specialized dermal fibroblasts and nerve endings, we leveraged a recently developed and highly sensitive method called uLIPSTIC (“Universal Labeling Immune Partnership by SorTagging Intercellular Contacts”)^30^. uLIPSTIC provided a means for us to efficiently label cells within the skin that directly come into contact with hair follicle stem cells at a time of our choosing during the repair process^30^. Our approach gave us a unique ability to characterize the specific cell types that temporally make direct contact with the multipotent stem cells of the hair follicle bulge niche following a partial thickness wound. The added ability to mark these dynamic cell-cell interactions enabled us to determine how molecular conversations change both spatially and temporally during the repair process.

With this information, we then employ genetic strategies to disrupt this intimate crosstalk and functionally probe the consequences. In doing so, we discovered that following injury, wound-induced stem cells embark upon a dialogue with neighboring fibroblasts and Schwann cells with the aim of guiding the return of sensory axons back to their specific homeostatic locales within the skin. Bringing genetic and cellular tools to the study, we further show that not only is this unanticipated intercellular axis crucial to the sensory repair process, but in addition, it is activated both in human wound healing and in skin exposed to a primary burn of sufficient severity to warrant surgical engraftment. Taken together, our findings yield important new insights into how skin stem cells respond to the wound microenvironment to induce and deploy intercellular signaling pathways to ensure that the neo-epidermal nerve niche is re-established coincident with wound closure.

## Results

### PDGFRa+ mesenchymal cells are enriched in the perifollicular niche during wound healing

The uLIPSTIC system exploits the ability of the enzyme transpeptidase sortase A (SrtA) on the surface of the donor cell (in this case the hair follicle stem cells [HFSCs]) to covalently transfer an intraperitoneally injected, biotin-labelled substrate to an N-terminal oligoglycine (G5) on the surface of each physically interacting neighbor (**Figure 1B**). In uLIPSTIC mice, the G5 recipient is ubiquitously expressed, while the donor machinery (SrtA) is preceded by a floxed STOP codon and hence only activated in CRE recombinase expressing cells. The system is ideal for its established capacity to label cells that directly contact neighbors without perturbing their intercellular interactions^30^.

By using Sox9-CreER and activating Cre recombinase during the early resting (telogen) phase of the hair cycle, we expressed SrtA exclusively in the HFSCs extending from the upper hair follicle to the bulge niche at the follicle base. After partial thickness wounding, the epidermis, sebaceous glands and upper hair follicle were removed, leaving only the SrtA-expressing SOX9+ multipotent stem cells in the anatomical region known as the ‘bulge’ to repair the missing skin epithelium (**Figures 1A-1B**)^20^. Thus, by varying the time after wounding, we could biotinylate, isolate and transcriptionally compare neighboring cells at single cell-resolution, in time and space as they directly and dynamically interacted with the SrtA^+^ bulge-derived stem cells.

We initiated uLIPSTIC-mediated biotin-transfer from these SOX9+ HFSCs to their immediate neighbors at day zero (homeostasis) and monitored how the interactions between the stem cells in the bulge region changed during the four days post-wounding (DPW) when they migrated into the wound bed and regenerated the neo-epidermis. By staging the timing of wounding at daily intervals, we could simultaneously process the biotinylated-interacting cells by fluorescence-activated cell sorting (FACS) to develop a stem cell ‘contact landscape’ of wound repair.

Initially, we binned the biotinylated stem cell-interacting cells based upon their surface expression of the CD45 (pan marker for immune cells); CD31 (vascular, including endothelial and lymphatic cells), PDGFRa (mesenchymal cells including fibroblasts, myoblasts), and S100B (neural crest cells, melanocytes and Schwann cells), as visualized by immunofluorescence quantified by FACS of single cell suspensions from the skins (**Figures 1C and 1D**). For this analysis, we excluded epithelial cells and minor cell types with a keen interest to identify prominent non-self cells that interact with the repairing epithelium at different stages of the repair process (**Figures S1A-S1C**).

At homeostasis, PDGFRa+ cells comprised approximately 40% of the cells in contact with the SOX9+ HFSCs. Moreover, relative to the total PDGFRa+ cells present within the total pool of wounded skin samples, a disproportionate number were biotinylated, reflecting their continued high level of direct contact with bulge-derived stem cells over the course of wound healing (**Figure 1E**). This was particularly intriguing given that during the abrasion, the upper dermis, rich in fibroblasts, was removed along with the epidermis, sebaceous gland and upper hair follicle. With these findings in hand and the previously noted role of PDGFRa+ mesenchymal cells in wound repair^31–33^, we turned our attention towards the wound healing dynamics taking place between the bulge-derived stem cells and the PDGFRa+ cells of the skin.

Across the HFSC contact landscape, the portion of contact-positive PDGFRa+ cells spiked upward at the onset of wounding, and then leveled before subsiding at 4 DPW (**Figure 1E**). We were intrigued by this trend because the ∼2-3 DPW window was when stem cells from the upper bulge niche had migrated upward to form the epithelial tongue required to regenerate the neo-epidermis (**Figures 1A and 1C**). The striking temporal differences specifically in those PDGFRa+ cells making direct contact with the stem cells was suggestive of a dynamic exchange between these cell populations during the healing process of restoring the upper dermis.

### At the onset of wound healing, the perifollicular space becomes enriched for cells that express GFRA1

After determining that PDGFRa+ cells made prominent direct contacts with bulge-derived migrating stem cells during wound repair, we sought to identify molecular markers that might distinguish these cells from counterparts more distal to the wound edge. To accomplish this, we coupled single-cell RNA sequencing (scRNA-seq) with our *Sox9-CreER uLIPSTIC* mouse line to capture the transcriptomic changes in stem cell-contacting and stem cell-non-contacting PDGFRa+ cells as they transited through the critical phases of wound repair **(Figures 2A and S2A**). Following stringent quality control, ∼1800 cells per timepoint were processed (**Figure S2B**). To enable rigorous downstream analyses, we enriched contact-positive PDGFRa+ cells against their contact-negative counterparts to set a 1:1 ratio of contact-positive to contact-negative PDGFRa+ cells at each timepoint (**Figure S2C**). After processing, we confirmed the broad PDGFRa+ cell capture by comparing markers of other cell types projected onto uniform manifold approximation and projection (UMAP) space. Gratifyingly, the anticipated cell identities of homeostatic stem cell contacts with PDGFRa+ cells were readily corroborated from what was already known in the literature about the telogen phase of the hair cycle: molecular signatures of dermal papillae (the specialized fibroblasts required to stimulate HFSCs at the bottom of the bulge to enter the hair cycle)^34,35^ and the dermal sheath (the specialized fibroblasts that abut the basement membrane of the telogen bulge)^36^ shined clearly in the analyses of the biotinylated PDGFRa+ cells (**Figures 2B and 2C**). In addition, the fibroblasts that scored as negative for contact with the stem cells exhibited a pan dermal fibroblast signature^36,37^ that included *Col1a1* and *Vim* transcripts (**Figures S2D and S2E**).

**Figure 2.**
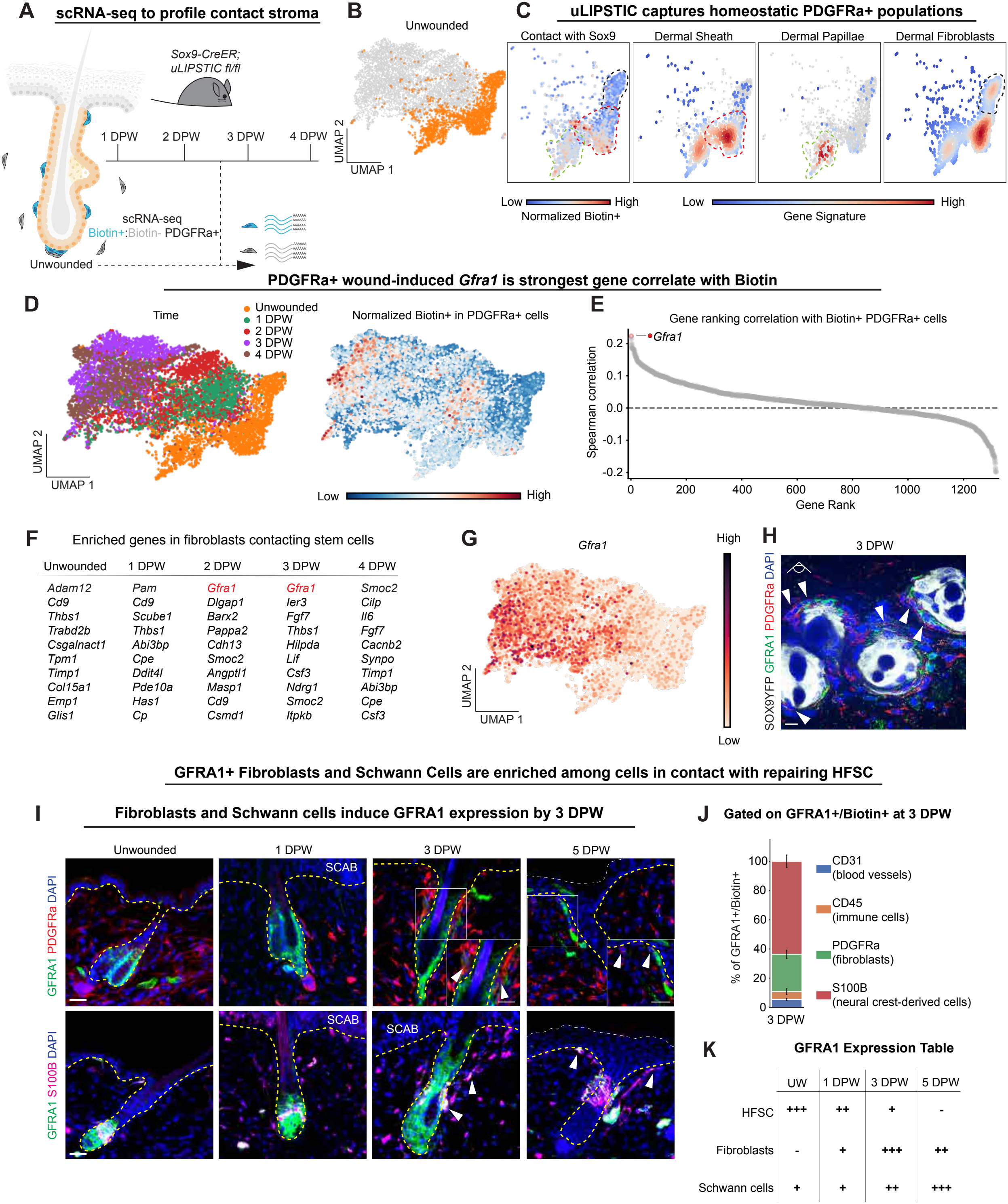
At the onset of wound healing, the perifollicular space becomes enriched for cells that express GFRA1. **(A)** Schematic of single-cell RNA sequencing (scRNA-seq) experiment over wound healing (n=2 mice per timepoint). **(B)** Uniform Manifold Approximation and Projection (UMAP) of 9,200 cells. Unwounded skin cells are highlighted in orange. **(C)** Homeostatic populations of PDGFRa+ cells as identified by gene markers and contact with the hair follicle as inferred through Biotin, whose labeling was dependent upon direct cell to cell contact with HF stem cells at t=0. **(D)** (Left) UMAP of wound healing time course colored by timepoint of collection. Unwounded (orange), 1 DPW (green), 2 DPW (red), 3 DPW (purple), 4 DPW (brown). (Right) UMAP with normalized contact per cell projected. **(E)** Gene rank versus contact signal over entire time course. Top-ranked gene, *Gfra1*, highlighted in red. **(F)** Top 10 genes correlated with contact signal per time point. *Gfra1* is highlighted in red. **(G)** *Gfra1* UMAP expression. **(H)** Whole mount imaging top-down view of 3 DPW skin. Scale bar= 10 μm. **(I)** (Top) Time course immunofluorescence of GFRA1 (green), PDGFRa (red) and DAPI (blue). (Bottom) Time course immunofluorescence of GFRA1 (green), S100B (magenta) and DAPI (blue). Scale bar = 25 μm. Inset scale bar = 25 μm. Arrows highlight GFRA1+ fibroblasts and Schwann cells. **(J)** Stacked barplot distribution of cells positive for GFRA1 and Biotin at 3 DPW. CD31 (Endothelial, blue), CD45 (Immune, orange), PDGFRa (Fibroblasts, green), S100B (Schwann cells and Melanocytes, red). N=3 mice. Error bars represent standard error of the mean. **(K)** Summary chart of GFRA1 expression in the repairing hair follicle niche over partial-thickness wound healing. +/- denote relative expression.

By using flow cytometry profiling and projecting annotated timepoints of collection across the data, it was clear that all five samples formed largely discrete clusters, suggesting that as PDGFRa+ cells respond to injury stress, they dynamically change their transcriptome (**Figure 2D**). By overlaying our normalized stem cell contact signature over UMAP space, we could visualize the temporal landscape of the healing process as PDGFRa+ cells formed direct contacts with epithelial stem cells at the wound front. Given this powerful substantiating evidence, we moved to the quantitative variables of space and time, collected in an unbiased manner, to interrogate spatiotemporal wound healing from the lens of epithelial-mesenchymal interactions.

The transcriptomes of the PDGFRa+ cells making contact with the stem cells were heterogeneous at each stage, which was expected given not only the diversity of PDGFRa+ cell populations within the skin, but also the dynamic changes that the HFSCs in the bulge region undergo as they migrate into the wound bed and re-epithelialize the missing epidermis. To ascertain which genes correlate with the contact signature, we ranked the top 1300 genes against the biotin signal of the PDGFRa+ cells across each time point and against the full dataset (**Figure S2F**). Interestingly, although *Gfra1* in the PDGFRa+ cells was not appreciable during homeostasis or even 1 DPW, by 2-3 DPW, *Gfra1* surfaced to become the top ranked gene that distinguished the bulge-derived interacting mesenchymal cells from their non-contacting counterparts (**Figures 2E and 2F**).

*Gfra1* encodes the receptor for the glial cell line-derived neurotrophic factor (GDNF) family, which has been reported to act as a neurotrophic receptor in directed cell migration^38,39^, kidney ureteric bud morphogenesis^40,41^, spermatogenesis,^42^ fibro-adipogenic progenitors following muscle injury^43^ and Schwann cells following sciatic nerve injury^44–46^. In analyzing our single cell RNA sequencing data, we discovered that *Gfra1* was upregulated in a broad swath of wound-activated PDGFRa+ cells that interacted with the migrating stem cell population, but not the unwounded state (**Figure 2G; compare with Figure 2B**).

To validate both the expression and localization of GFRA1 fibroblasts, we performed whole mount 3D immunofluorescence on 3 DPW skin using a Sox9-CreER; LSL-YFP lineage trace mouse model. Indeed, we observed robust protein co-expression of GFRa1 and PDGFRa within the perifollicular niche at 3 DPW, forming collar-like structures around the wound edge (**Figures 2H and S2H**). This subpopulation of GFRA1+ mesenchymal cells was substantially closer to SOX9+ wound-edge epithelium compared against the otherwise broadly expressed PDGFRa+ throughout the dermis (**Figure S2I**).

We also observed other, PDGFRa-negative, GFRA1+ cells in close contact with the repairing hair follicle. To gain further insights, we turned to immunofluorescence microscopy. Consistent with our scRNA-seq analyses and that of prior literature^47^, during homeostasis, GFRA1 was most robustly found in the bulge HFSCs (**Figure 2I**). Consistent with our single cell analyses, it was not found in PDGFRa+ interacting cells until 3 DPW, at which time, its expression in the bulge had begun to wane (**Figures 2I and S2G**)^26^. At this time, GFRA1 immunostaining began to appear not only in putative fibroblasts in the upper dermis but also in structures that were morphologically similar to nerve endings (arrowheads).

To pinpoint the origins of these dermal GFRA1+ cells, we again turned to flow cytometry, this time gating on GFRA1+ instead of PDGFRa+ to profile the biotin-labeled cells from our partial-thickness wounds of tamoxifen-induced, *Sox9-CreER; uLIPSTIC* mouse skin. Interestingly, S100B+ neural crest-derived cells made up the majority of GFRA1+ cells in contact with the hair follicle at 3 DPW, with fibroblasts as the next most prominent (**Figures 2J and S2J**). Both populations of cells showed signs of *Gfra1* induction following injury, suggestive of a wound-induced, multicellular GFRA1 niche at 3 DPW.

While the morphology of our immunolabeling was more suggestive of Schwann cells as the identity of the S100B+ GFRA1+ cells, melanocytes also derive from the neural crest. We therefore utilized a Sox10-CreER; R26-LSL-YFP mouse line to lineage trace the neural crest derived cells and then discriminated between melanocytes and Schwann cells with additional markers. Gating for and against c-Kit, which labels mature melanocytes, YFP+/c-Kit+ cells did not express GFRA1 either at homeostasis, or at 3 DPW (**Figure S2K**). By contrast, YFP+/c-Kit negative cells were largely negative for GFRA1 at homeostasis, but robustly induced it by 3 DPW (shown).

These data not only bolstered the association of GFRA1 with sensory nerve Schwann cells of wounded tissue, but also revealed a marked, dynamic expression pattern of GFRA1 as fibroblasts and then Schwann cells interacted with the epithelial stem cells during the course of recovery^48^ (**Figure 2K**). Collectively, our results exposed GFRA1 as a wound-induced receptor expressed by both a subpopulation of perifollicular fibroblasts and proximal Schwann cells, forming a GFRA1+ wound-induced niche.

### Stem cells at the wound edge induce GDNF which stimulates epithelial repair kinetics, Schwann cell localization and innervation

With the data exposing GFRA1 as a wound-induced receptor enriched among the PDGFRa+ mesenchymal cells and Schwann cells making contact with HF-derived stem cells at 3 DPW, we looked to the re-epithelializing wound front for cells that might express the cognate ligand, GDNF. To this end, we revisited previously-collected scRNA-seq of lineage-traced bulge HFSCs collected at unwounded, and at 3 and 5 days after introducing a partial-thickness wound which removed the epidermis and the upper hair follicle, but retained the bulge niche of HFSCs (**Figure 3A**)^26^.

**Figure 3.**
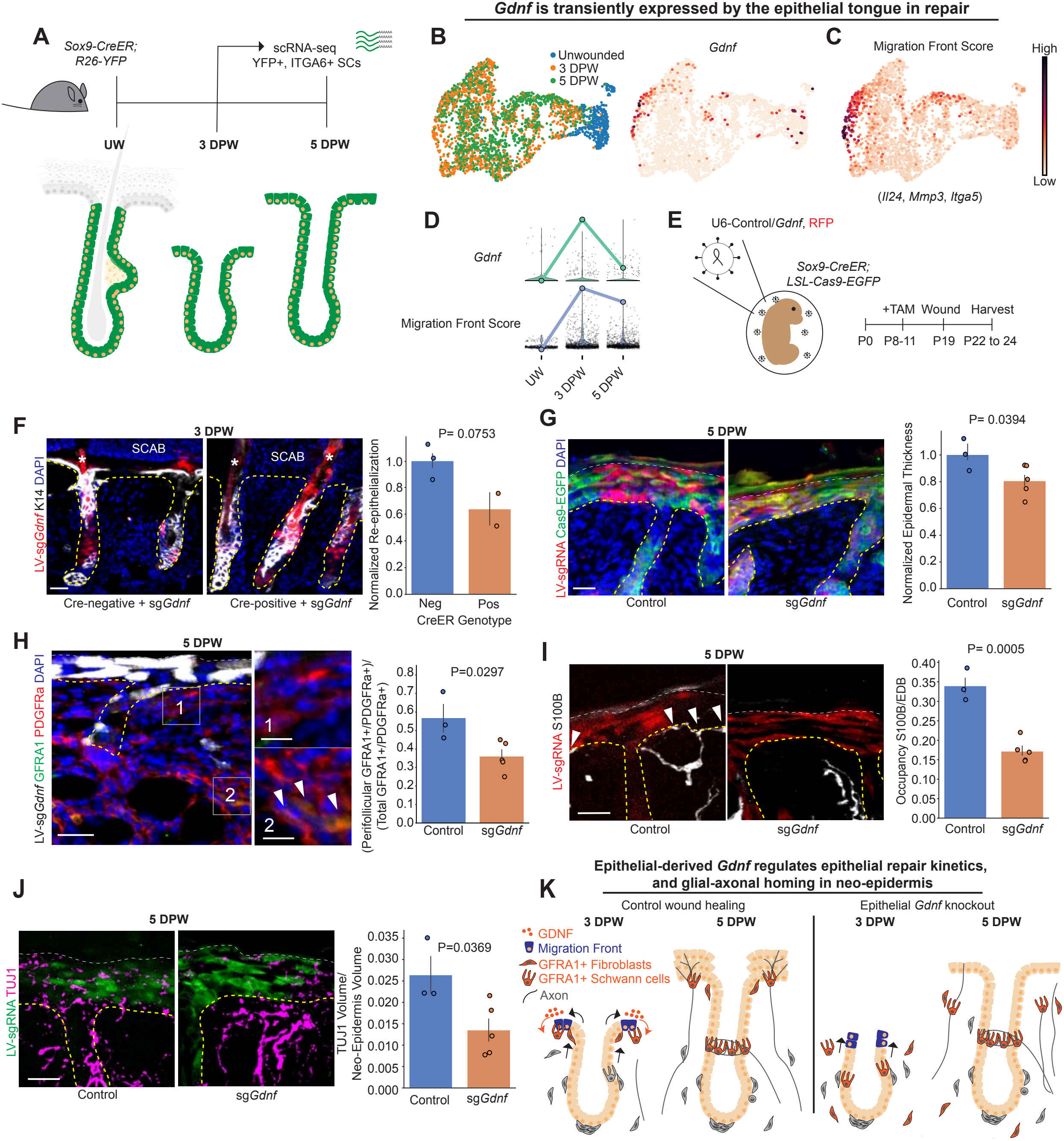
Stem cells at the wound edge induce GDNF which stimulates epithelial repair kinetics, Schwann cell localization and innervation. **(A)** Experimental Schematic of previously processed hair follicle stem cells (HFSC) over partial-thickness wounding for scRNA-seq from Novak *et al*.^26^. **(B)** (Left) Timepoints of collection projected onto UMAP of HFSC over partial-thickness wound repair. Unwounded (blue), 3 DPW (orange), 5 DPW (green). (Right) UMAP of HFSC *Gdnf* expression during wounding. **(C)** Migration front score projected onto HFSC in UMAP space. **(D)** Expression average over time of *Gdnf* (top) and migration front (bottom) over HFSC wound repair. Line plot is normalized to each respective max and min expression over wound healing. **(E)** Schematic of Sox9-CreER; LSL-Cas9-EGFP *in utero* lentiviral transduction experimental setup. **(F) (**Left) Representative image of Cre-negative littermate transduced with sg*Gdnf* collected 3 DPW. (Middle) Cre-positive littermate transduced with sg*Gdnf* collected at 3 DPW. K14 (white), LV-sg*Gdnf* (red), DAPI (blue). (Right) Quantification of re-epithelialization for each genotype. Control n= 3 mice, sg*Gdnf* n=2 mice. Scale bar = 25 μm. **(G)** (Left) sgChromosome8 (Control) sgRNA epithelial thickness at 5 DPW. (Middle) sg*Gdnf* epithelial thickness at 5 DPW. (Right) Quantification of epithelial thickness. Control n=3 mice, sg*Gdnf* n=5 mice. Scale bar = 25 μm. **(H)** Spatial distribution of GFRA1+ fibroblasts at 5 DPW following knockout of *Gdnf.* Control n=3 mice. sg*Gdnf* n= 5 mice. Scale bar = 25 μm. Insets correspond to labeled regions. Inset scale bar = 15 μm. **(I)** (Left) S100B staining of control skin 5 DPW. (Middle) S100B staining of sg*Gdnf* at 5 DPW. (Right) Quantification of S100B occupancy along epidermal-dermal border. Control n=3 mice. sg*Gdnf* n= 5 mice. Scale bar= 25 μm. **(J)** (Left) TUJ1 (magenta) staining of skin 5 DPW, in regions transduced with lentivirus (green). (Right) quantification of normalized TUJ1 volume in neo-epidermis. Control n=3 mice, sg*Gdnf* n=5 mice. Scale bar = 25 μm. **(K)** Summary of current conceptual model. Error bars represent standard error of the mean. Statistical significance was determined using two-tailed unpaired Student’s t tests.

Intriguingly, *Gdnf* expression was largely absent in homeostatic HFSCs. However, following wounding, it became highly expressed in a small cohort of epithelial cells which were marked by the additional expression of *Il24, Mmp3* and *Itga5* (**Figures 3B, 3C and S3A**). Notably, this program of gene expression identified this population as the re-epithelializing stem cells at the migratory front of a wound^16,49,50^. We validated these specific spatiotemporal expression dynamics by immunofluorescence microscopy. Consistent with the transcriptional dynamics, GDNF was not detected in homeostatic HFSCs, but upon wounding, it localized prominently at the re-epithelializing wound front, marked by Integrin α5 (**Figure S3B**). Moreover, the expression pattern kinetics of *Gdnf* showed a transient nature, not seen with other signifying components of the migrating epithelium (**Figure 3D**). Taken together, these findings pointed to the view that GDNF was selectively and specifically induced within the migrating tongue of the re-epithelializing front of the wound bed. This GDNF expression pattern was a mirror image of the GFRA1 patterns in the fibroblasts and Schwann cells that were directly interacting with these HF-derived epithelial stem cells at this time.

To assess whether the co-localization of these cell populations and their GDNF-GFRA1 expression reflected a functional importance, we leveraged our powerful *in utero* lentiviral delivery method to introduce a small guide *Gdnf* RNA (sgRNA)-containing lentivirus into the amniotic fluid of E9.5 *Sox9-CreER; Cas9-EGFP* embryos. This method ensured selective and stable transduction of the epithelial stem cell precursors of the skin by E10.5^51^. By topically applying 4-hydroxy tamoxifen (4-OHT) to the back skin of the pups at postnatal day 8-11, we then subsequently activated Cre recombinase to delete *Gdnf* specifically in the stem cells of the HF. By waiting until the resting phase marking of the completion of the first hair cycle, where the bulge demarcates the base of the HF, we then performed partial-thickness wounding and examined the consequences of GDNF loss of function on repair (**Figure 3E**).

The expression of RFP throughout the wild-type skin epithelium verified the efficiency of lentiviral transduction, and its presence at 5 DPW indicated that the *Gdnf-*null HFSCs and their progeny had survived the wound repair process (**Figures S3C and S3D**). Notably, however, at 3 DPW, it was clear that the migration of the *Gdnf-*null epithelial tongue was delayed over its control counterpart and this was accompanied by a significant reduction in epithelial thickness by 5 DPW (**Figures 3F and 3G**). Moreover, at this time, there was a marked paucity of GFRA1+ fibroblasts near the dermal-epidermal border (**Figure 3H**, Box 1).

Our temporal transcriptome and uLIPSTIC interaction data showed that GDNF was induced by SOX9+ wound-edge HF-derived stem cells at a time when they had already downregulated GFRA1, and also when they were directly interacting with not only GFRA1+ fibroblasts but also GFRA1+ Schwann cells. We therefore turned next to addressing the consequences of abrogating epithelial tongue GDNF on axonal migration wound repair. We first examined the neural crest-derived cells by immunolabeling the 5 DPW skin with S100B, a marker of Schwann cells. In contrast to 5 DPW in skin transduced with control sgRNA, 5 DPW skin whose epithelium was null for *Gdnf* showed a discontinuous and sometimes complete absence of S100B signal at numerous sites along the epidermal-dermal border relative to control (**Figure 3I, quantifications at right**). By contrast, in the lower dermis which was spared in the partial-thickness wound, the Schwann cell pattern was unperturbed. Taken together, these findings suggested a specific perturbation of the neo-Schwann cell tracks following injury when the neo-epithelium lacks the ability to make GDNF.

Given that the main role of Schwann cells is to support axons of the nerve fibers and their recruitment during wound repair,^52^ we used the broad nerve marker TUJ1 to conduct a pan-nerve assessment of neo-innervation during the repair process. By 5 DPW, robust innervation had been restored throughout ‘control guide’ transduced tissue, with nerve endings interspersed in the newly formed epidermis (**Figure 3J**). By contrast, the neo-epidermal skin epithelium lacking GDNF remained largely devoid of nerve endings. These data supported the notion that abrogating GDNF from the migrating tongue has multiple consequences on the repairing epithelium, including delays in restoring the denuded epidermis and in re-establishing the upper papillary dermal fibroblasts and axonal endings that were disrupted by the wound (**Figure 3K**).

### GFRA1+ Schwann cells communicate with GDNF+ epithelial stem cells at the wound edge to drive neuronal regeneration

Since *Gfra1* was rapidly downregulated in wild-type HFSCs upon wounding and conversely induced in the associated fibroblasts and Schwann cells as HFSCs moved upward into the wound bed, we reasoned that the delays in re-establishing the *Gdnf-*null neo-epidermis must be indirect rather than direct. We therefore asked whether the thinner neo-epidermis in the *Gdnf* null wound front was rooted in the defects within the GFRA1+ fibroblasts, the GFRA1+ Schwann cells or both. To address this issue, we first focused on using *Gfra1* floxed mice crossed to mice harboring the *Sox10* promoter to drive CreER in neural crest-derived cells. By topically applying tamoxifen to the mouse skin, we could then favor the preferential targeting of *Gfra1* ablation in the Schwann cells (and not the fibroblasts) (**Figures 4A and S4A**).

**Figure 4:**
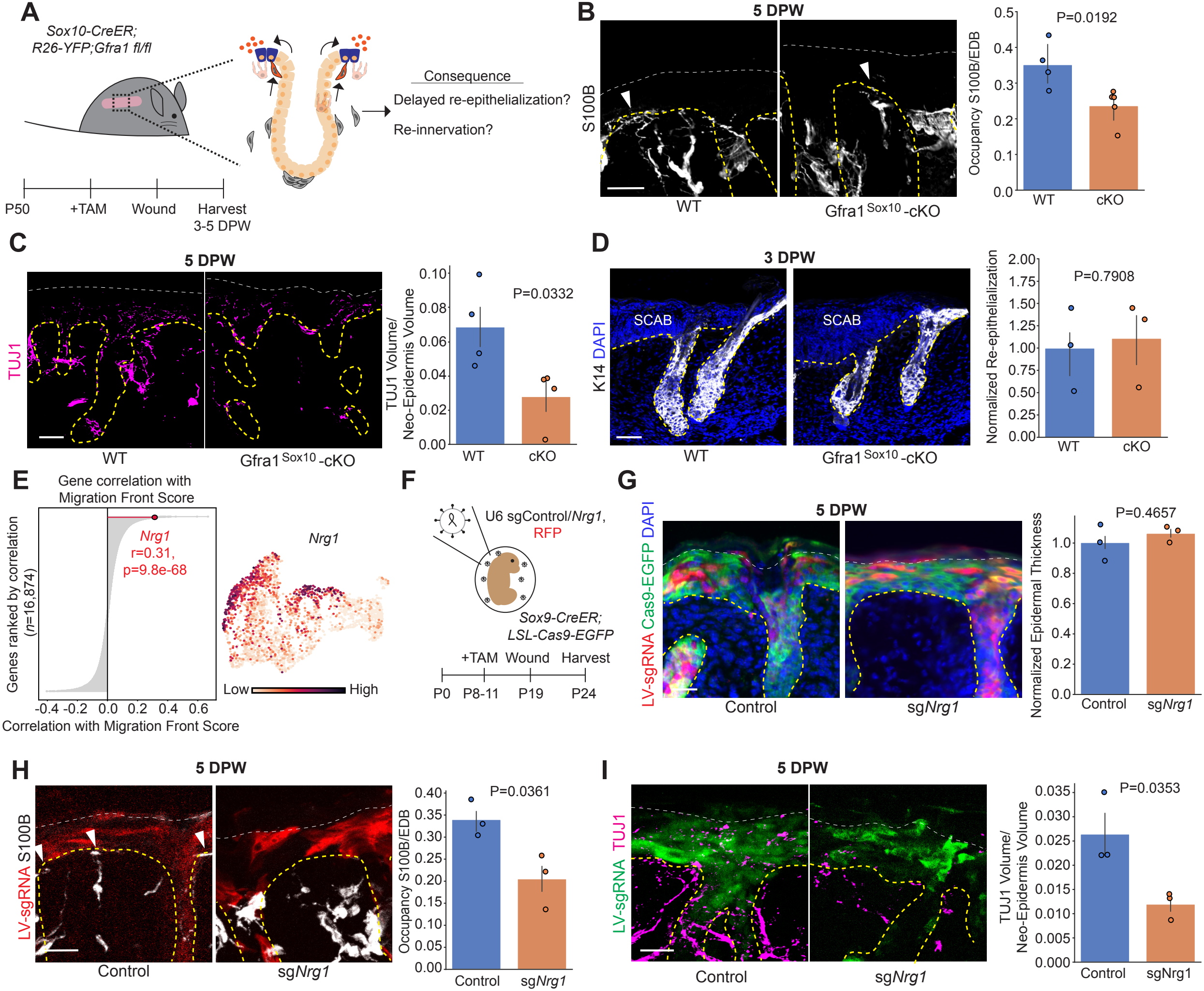
GFRA1+ Schwann cells communicate with GDNF+ epithelial stem cells at the wound edge to drive neuronal regeneration**. (A)** Schematic of Sox10-CreER; R26-YFP; *Gfra1* fl/fl (*Gfra1*^Sox10^-cKO) wounding. **(B)** (Left) WT and *Gfra1*^Sox10^-cKO S100B (white) staining at 5 DPW. (Right) Quantification of S100B occupancy along epidermal-dermal border. WT n= 4 mice. *Gfra1*^Sox10^-cKO n= 5 mice. **(C)** (Left) WT and *Gfra1*^Sox10^-cKO TUJ1 (magenta) staining at 5 DPW. (Right) Quantification of TUJ1 normalized volume in neo-epidermis. WT n= 4 mice. *Gfra1*^Sox10^-cKO n = 4 mice. Scale bar = 50 μm. **(D)** (Left) K14 staining of WT (blue) and *Gfra1*^Sox10^-cKO (orange) at 3 DPW. (Right) Quantification of re-epithelialization at 3 DPW. WT n= 3 mice. *Gfra1*^Sox10^-cKO n = 3 mice. **(E)** (Left) Gene ranking versus correlation with epithelial migration front score. *Nrg1* highlighted in red. (Right) UMAP of *Nrg1* expression in HFSC over wound repair. **(F)** Schematic of Sox9-CreER; LSL-Cas9-EGFP *in utero* lentiviral transduction experimental setup. **(G)** (Left) Control sgRNA epithelial thickness at 5 DPW. (Middle) sg*Nrg1* epithelial thickness at 5 DPW. (Right) Quantification of epithelial thickness. Control n=3 mice, sg*Nrg1* n=3 mice. Scale bar = 25 μm. **(H)** (Left) S100B staining of control and sg*Nrg1* at 5 DPW. (Right) Quantification of S100B occupancy along epidermal-dermal border. Lentivirus transduced epithelium shown in red. Scale bar= 25 μm. Control n=3 mice, sg*Nrg1* n=3 mice. **(I)** (Left) TUJ1 staining (magenta) of control and sg*Nrg1* at 5 DPW. (Right) Quantification of TUJ1 normalized volume. Lentivirus transduced epithelium shown in green. Control n=3 mice, sg*Nrg1* n=3 mice. Scale bar= 25 μm, unless otherwise denoted. Error bars represent standard error of the mean. Statistical significance was determined using two-tailed unpaired Student’s t tests.

We next performed partial-thickness wounding on these mice and analyzed timepoints along tissue repair (**Figure 4A**). We first looked at the 5 DPW timepoint and observed a significant reduction in Schwann cells present at the regenerating epidermal-dermal border, phenocopying the effect on Schwann cell positioning that we had observed when we abrogated epithelial GDNF (**Figure 4B**, arrowheads and quantifications at right). Consistent with the role of Schwann cells supporting innervation, we also observed a decrease in TUJ1 staining in the neo-epidermis (**Figure 4C**). Based upon these data, axonal regeneration was perturbed whether we ablated *Gfra1* in Schwann cells or *Gdnf* in the epithelializing stem cells at the wound front. However, this circuitry did not appear to cause the defect in re-epithelialization seen when *Gdnf* was ablated (**Figures 4D and S4D**). We return to this issue again below.

Thus far, our findings underscored the importance of GDNF-GFRA1 signaling between the epithelial tongue and the Schwann cells in restoring the neuronal network in the skin following injury. The data further ruled out indirect perturbations emanating from epidermal or dermal perturbations as a cause of the axonal defects seen when this signaling was compromised. We therefore turned to addressing whether there might be other signals emanating from the neo-epithelium could support and bolster this intercellular coordination. Probing deeper, we re-examined our prior scRNA-seq data on wound-induced, HF-derived stem cells^20^ and plotted all genes and their correlation with the migration front. Intriguingly, Schwann cell trophic factor *Nrg1* was among the top ranked genes strongly correlating with the migration front (**Figures 4E and S4B**). NRG1 is a critical survival factor for glial cells and is normally expressed by neurons when Schwann cells are needed to myelinate axons and participate in juxtacrine signaling^53^.

Again, and in striking opposition to that seen when *Gdnf* was targeted for ablation, re-epithelialization was seemingly normal irrespective of whether *Nrg1* was ablated specifically in the HF-derived stem cells or *Gfra1* was ablated specifically within the GFRA1+ Schwann cell population (**Figures 4F and 4G**). However, upon conditional ablation of *Nrg1* using Cas9-mediated targeting, Schwann cells lacking these neurotrophic factors failed to localize efficiently to the neo epidermal front following a wound, as did their associated TUJ1+ neurons (**Figures 4H and 4I**). Overall, these collective data revealed that perturbing epithelial: Schwann cell signaling, either by *Gfra1* ablation in Schwann cells or epithelial knockdown of either *Gdnf* or *Nrg1* elicited gross delays in axonal regeneration at the wound bed.

### GFRA1+ fibroblasts at the wound edge interact with GDNF+ stem cells to coordinate neo-epidermal regeneration

As the wound delays in the restoration of the upper dermis and epidermis following stem cell loss of GDNF were not attributable to the loss of GFRA1 signaling in the Schwann cells, we looked instead for these roots within the GFRA1+ fibroblasts that interacted with the GDNF+ stem cells in the wound bed. To interrogate this possibility, we bred the *Gfra1* fl/fl mice to mice harboring a transgene in which the *PDGFRa* promoter drove CreER. By topically applying tamoxifen to the mouse skin, we could then preferentially target *Gfra1* ablation in the fibroblasts (**Figures 5A and S5A**).

**Figure 5.**
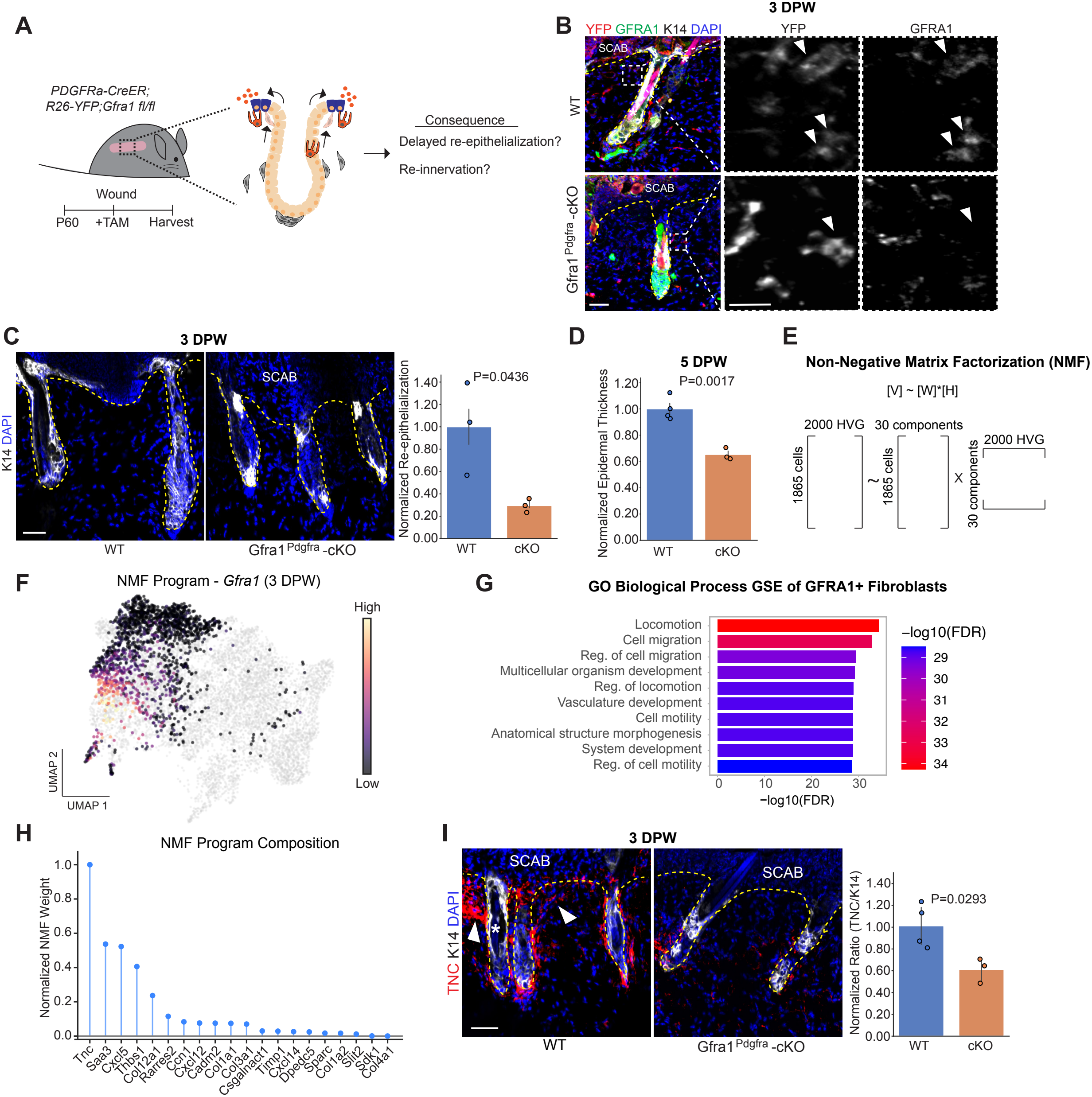
GFRA1+ fibroblasts at the wound edge interact with GDNF+ stem cells to coordinate neo-epidermal regeneration. **(A)** Schematic of PDGFRa-CreER; R26-YFP;*Gfra1* fl/fl (*Gfra1*^PDGFRa^-cKO) wounding experiments. **(B)** (Top) WT and *Gfra1*^PDGFRa^-cKO (Bottom) 3 DPW YFP (red), GFRA1 (green), K14 (white) staining, DAPI (blue). Scale bar= 25 μm. Inset: Representative YFP (left) and GFRA1 (right) channels. Arrows identifying recombination in YFP+ cells. Scale bar = 10 μm. **(C)** (Left) K14 staining at 3 DPW of WT and (middle) *Gfra1*^PDGFRa^-cKO. (Right) Quantification of percent re-epithelialized at 3 DPW. WT n=3 mice, *Gfra1*^PDGFRa^-cKO n=3 mice. Scale bar = 25 μm. **(D)** Quantification of epithelial thickness at 5 DPW. WT n=4 mice, *Gfra1*^PDGFRa^-cKO n=3 mice. **(E)** Schematic of Non-negative matrix factorization (NMF) to identify gene programs in scRNA-seq data. **(F)** UMAP projection of NMF program most strongly associated with *Gfra1* expression at 3 DPW. **(G)** GO-term analysis of biological processes significantly enriched in NMF program most associated with *Gfra1* expression. **(H)** Normalized NMF weights defining genes associated with *Gfra1* NMF program. **(I)** (Left) Immunofluorescence of WT and (middle) *Gfra1*^PDGFRa^-cKO staining of TNC (red), K14 (white), and DAPI (blue) at 3 DPW. (Right) Quantification of K14-associated TNC. WT n= 4 mice. *Gfra1*^PDGFRa^-cKO n=3 mice. Scale bar= 25 μm. Error bars represent standard error of the mean. Statistical significance was determined using two-tailed unpaired Student’s t tests.

In contrast to control skin or to the skin where *Gfra1* ablation had been specifically targeted in the Schwann cells, the skin where *Gfra1* ablation occurred in PDGFRa+ cells displayed a significant delay in re-epithelialization at 3 DPW, which was manifested in a subsequently thinner neo-epidermis at 5 DPW (**Figures 5B-5D**). The presence of an epithelial phenotype when targeting was with a mesenchymal-specific Cre provided compelling evidence that the perturbations in re-epithelialization did not originate from a loss in homeostatic expression of GFRA1 in the bulge. Rather, it appeared to be engrained within the wound bed, where we had observed GDNF induction in the stem cells at the re-epithelializing front. Together, these findings underscored the paracrine nature of GDNF-GFRA1 signaling between stem cells and fibroblasts at the regeneration front.

Investigating further, we returned to our fibroblast wound healing scRNA-seq data, and performed “non-negative matrix factorization” (NMF) specifically on 3 DPW cells to identify biologically-grounded gene programs (**Figure 5E**)^54^. NMF is well-adapted to scRNA-seq datasets because it yields additive program weights that reflect the underlying biological structure in the data determined by co-variance. A gene that has high weight associated with a program suggests that the gene co-varies and may be co-regulated by the program^55,56^.

To gain insights into how GFRA1+ fibroblasts might be regulating wound-front epithelial stem cells at 3 DPW, we performed gene ontology (GO) enrichment analysis on the NMF program most strongly associated with peak *Gfra1* expression in fibroblasts^57^ **(Figures 5F and 5G**). Notably, GO-term analysis indicated that the GFRA1+ fibroblasts were involved in regulating cell motility, locomotion and morphogenesis during repair. Further dissecting the GFRA1-associated program into what genes most strongly contributed to program enrichment, we found several genes involved in inflammation (*Cxcl5, Ccn1, Saa3*), consistent with the close proximity of the GFRA1+ fibroblasts to the wound bed (**Figure 5H**). Of additional intrigue were *Tnc, Thbs1* and *Col12a1,* known to be involved in cell-matrix interactions^58–62^ and the provisional matrix that enhances cellular migration in other wound contexts ^63,64^.

When taken together with the epithelial phenotype of PDGFRa-Cre-mediated ablation of *Gfra1*, these data point to the view that through their direct interactions with the stem cells at the wound front, GFRA1+ fibroblasts boost re-epithelialization by secreting a nascent matrix at the wound edge. To pursue this hypothesis further, we took WT and *PDGFRa-*driven *Gfra1* null samples at 3 DPW, a stage preceding substantial epithelial tongue migration. Selecting a proxy for the provisional matrix program, we chose Tenascin-C given its number 1 ranking in the NMF Program weighting (**Figure 5H**). By immunofluorescence, Tenascin-C resided almost exclusively at the wound edge of control skin. In marked contrast, Tenascin-C failed to concentrate at the wound edge when *Gfra1* was ablated specifically in the PDGFRa+ cells (**Figure 5I**).

In summary, these data showed that epithelial-derived GDNF orchestrates fibroblast-stimulated deposition and epithelial repair kinetics, and bridges them with Schwann cell-mediated re-innervation of the neo-epidermis. These findings suggested that the stem cell migration tongue uses one signaling mechanism to communicate simultaneously with both glial and stromal compartments so that restoration of tissue function is triggered immediately upon wound closure. These findings further highlight the role of stem cells as spatiotemporal signaling hubs that direct the re-establishment of tissue fidelity after injury.

### Multicellular GFRA1+ niche is conserved in human punch biopsy and burn tissue

The identification of a transient GDNF-GFRA1 circuit that synchronizes re-epithelialization, fibroblast and extracellular matrix remodeling and innervation during wound healing prompted us to ask whether this mechanism is conserved in a clinically relevant setting. To address this question, we characterized different models of human wound healing.

We began by mining published temporal scRNA sequencing data from the healing process of human skin punch biopsy wounds^65^. Interestingly, although the precise gene expression programs differed, signs of GDNF-GFRA1 signaling dynamics were evident between the epidermis, fibroblasts and Schwann cells of human skin. Thus, although *GDNF* was expressed in the Schwann cells of homeostatic human skin, by 1 DPW, its expression had shifted to the epidermal keratinocytes, mirroring our mouse data (**Figures 6A and 6B**). Additionally consistent with our mouse partial-thickness wound studies, *GFRA1* was detected almost exclusively in fibroblasts and Schwann cells whether during human skin homeostasis or after punch wounding. To corroborate these transcriptomic dynamics, we turned to published Visium spatial transcriptomic data of human skin wound repair^65^, enabling spatial resolution in scRNA-seq data. Looking to the collected Visium data, we observed a slight, but spatially localized, upregulation of *GDNF* overlapping with the migration front epithelium at 1 DPW (**Figure 6C**). Notably, at 1DPW, mesenchymal *GFRA1* also changed its spatial distribution from disperse to localized beneath the migration front. Using *PLP1*, a canonical marker of Schwann cells, we detected enrichment within proximity of the migration front adjacent to its wound-induced support factor, *NRG1*. Together, these data provided compelling evidence that both the transcriptomic signature and spatial localization of the GDNF-GFRA1 axis are conserved across human and mouse irrespective of whether the wound was full or partial thickness.

**Figure 6.**
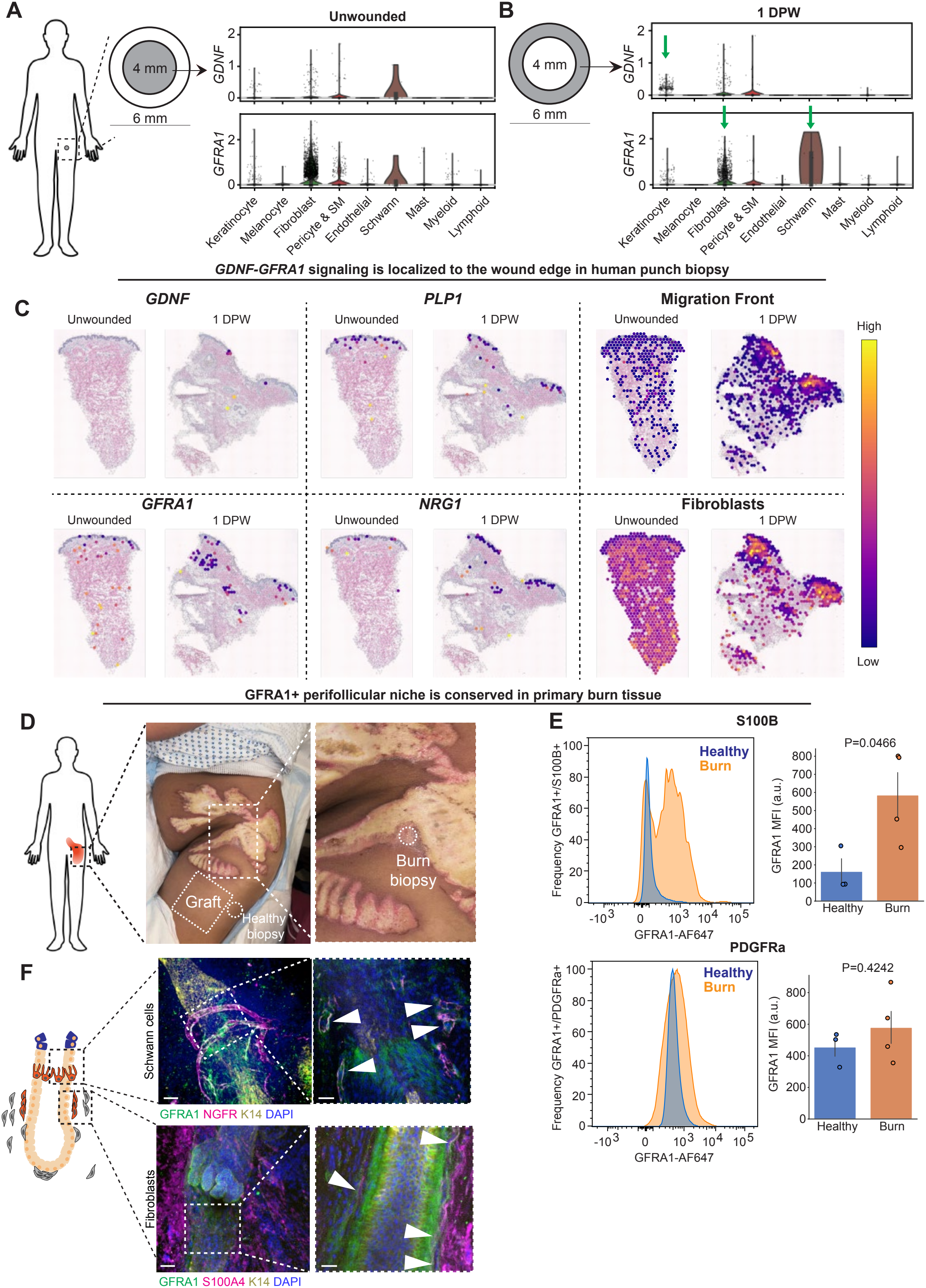
Multicellular GFRA1+ niche is conserved in human punch biopsy and burn tissue. **(A)** (Left) Schematic of human punch biopsy for homeostatic skin. (Right) Major cell types expression profiles of *GDNF* (top), and *GFRA1* (bottom) in healthy skin from Liu *et al*.^65^. SM= Smooth Muscle Cell. **(B)** (Left) Schematic of human punch biopsy for wounded skin at 1 DPW. (Right) Green arrows highlight changes in expression to key cell types. **(C)** Re-analyzed Visium spatial transcriptomic data from Liu et *al*.^65^ highlighting expression of *GDNF*, *GFRA1*, *PLP1*, *NRG1*, annotated Epithelial Migration Front, and Fibroblasts. **(D)** Schematic location of patient treated for burn and locations for burn tissue biopsies. **(E)** MFI FACS Quantification of (top) S100B and (bottom) PDGFRa expression of GFRA1. N=3 healthy samples, n=4 burn samples. **(F)** (Top) Whole mount imaging of burn biopsy with repairing hair follicle collected at post-burn day 9 (KRT14, yellow), GFRA1 (green), NGFR (magenta), and DAPI. Scale bar = 50 μm. Inset: cross section of repairing hair follicle. Scale bar = 10 μm. Arrows identify GFRA1+ Schwann cells. (Bottom) Whole mount imaging of burn biopsy collected at post-burn day 16 with repairing hair follicle (KRT14, yellow), GFRA1 (green), fibroblasts (S100A4, magenta), and DAPI. Scale bar = 50 μm. Inset: cross section of repairing hair follicle. Scale bar = 30 μm. Arrows identify GFRA1+ fibroblasts. Error bars represent standard error of the mean. Statistical significance was determined using two-tailed unpaired Student’s t tests.

To further test the conservation of the GDNF-GFRA1 axis, we turned to burn wound healing where the damaged skin of the acceptor site is scraped to provide a clean bed for engraftment of healthy donor site skin excised from the unburned skin of the same patient^66^. The engrafted skin consists of epidermis and upper dermis, leaving the donor site to experience an abrasion wound resembling that of the partial-thickness wound in our mice (**Figure 6D**). By analyzing full thickness biopsies adjacent to the unwounded (t=0 donor) and the wound (burn) sites, we used flow cytometry for markers of activated Schwann cells and fibroblasts. Consistent with the human punch biopsy data, we observed a robust upregulation in *GFRA1* in the Schwann cells from the wound tissue adjacent to the burn site compared to the healthy tissue adjacent to the donor site. Unlike Schwann cells, which upregulated *GFRA1* in response to injury, *GFRA1* expression in fibroblasts remained relatively constant (**Figure 6E**).

To gain further insight, we performed 3D whole mount imaging on a skin biopsy taken at 9 days post-burn. Although hair follicles were rare, they were surrounded by GFRA1+/NGFR+ Schwann cells (**Figure 6F, top**). In a sample from a different patient, whose wound-edge skin was taken at 16 days post-burn, we observed the KRT14+ hair follicles ensheathed by a layer of GFRA1+ cells, then surrounded by a layer of GFRA1+/S100A4+ fibroblasts, and then GFRA1-negative fibroblasts (**Figure 6F, bottom**). While fibroblasts did not appear to change their overall expression of GFRA1, GFRA1+ fibroblasts spatially surrounded the repairing hair follicle, similar to mouse wound healing. Overall, despite some differences in the gene expression patterns and wound responses between human and mouse skin, the presence of the GDNF-GFRA1 axis in both human punch wounds and partial thickness burn tissue where underlying HFSCs could still repair the wound suggests conservation of this axis in the repair process.

## Discussion

How multiple, often disparate, tissue tasks are mechanistically balanced and executed remains poorly understood. Using a partial-thickness wound model where we disrupted the structural integrity and the stem cell niches selectively comprising only the upper half of the skin, we unearthed molecular circuitries that coordinate repair of the epidermal barrier, upper dermal fibroblasts and nerve endings in the upper skin. We also distinguished these wound-coordinating factors from those involved in governing the survival and/or integrity of each cell type.

Contrary to relatively rare full-thickness wounds, which imperfectly repair and often lead to scarring and perturbations in nerve function, frequently occurring partial-thickness wounds re-establish the structural fidelity of the original tissue, with minimal permanent side effects. Equipped with a wound model that most closely restores homeostasis to a naïve-like state, and a mouse model that enables single cell resolution in mapping spatial contexts *in vivo*, we discovered a mechanism which ensures that restoring the skin’s barrier epithelium proceeds in tandem with re-establishing the upper papillary dermis and re-innervation of the tissue (**Figure 7A**).

**Figure 7.**
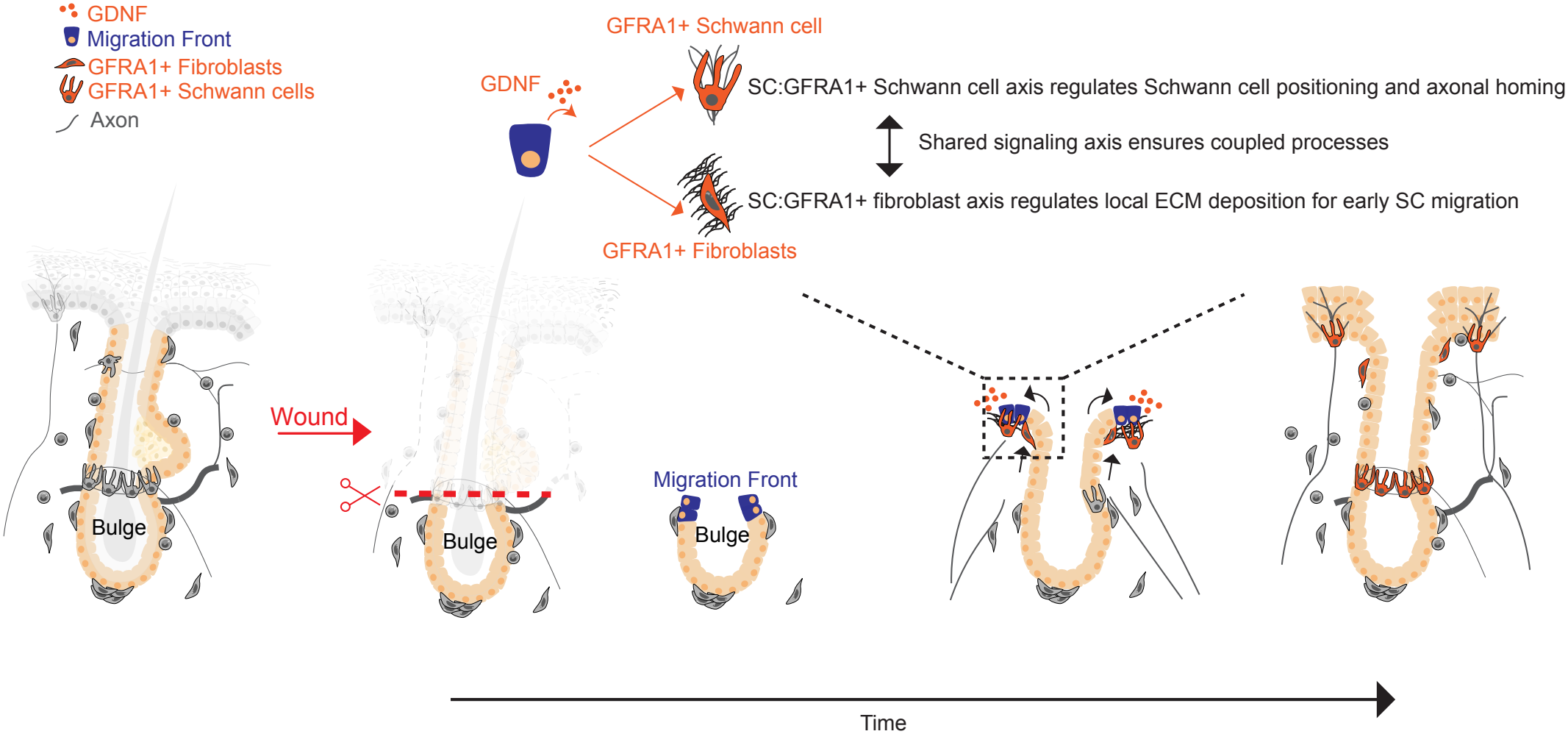
(A) Conceptual model schematic of partial-thickness wound healing: GDNF-GFRA1 axis coordinates wound closure with Schwann cell-positioning and neuronal re-innervation during tissue repair.

In prior studies from our laboratory, we identified the epithelium as a central hub in skin repair by discovering that its stem cells at the wound edge activate interleukin IL-24, which then stimulates reparative IL-24 receptor positive macrophages, blood vessels and fibroblasts in the wound bed^16^. In the present study, we used the powerful uLIPSTIC technology to identify the cells that temporally come into direct contact with the epithelial stem cells at discrete stages of the wound repair process. With this approach, we unearthed hitherto unrecognized signaling events initiated by the wound edge epithelial stem cells, and crucial for the coordinated repair of the epidermis, basement membrane/ECM, upper dermal fibroblasts and Schwann cells/nerve endings.

In the early phases of wound repair, the stem cells reaching the wound bed activate GDNF to recruit and directly stimulate nearby GFRA1+ fibroblasts, which in turn re-establish the upper papillary dermis and fuel re-epithelialization to restore the skin’s barrier. As we learned, the kinetics of GDNF expression that drives this mesenchymal: epithelial exchange is triggered only after the stem cells migrate into the wound bed. This coordinated delay in signaling provides new insights into the well-documented delay in the proliferation of the epidermal cells that follows their migration into the wound bed after injury and is also known to occur during development^67–70^.

Intriguingly, GDNF expressed by the epithelial stem cells also signaled to GFRA1+ Schwann cells, coupling wound closure with the return of resident nerve endings that had been severed in the injured region of the skin. During development, axons are thought to guide the Schwann cells to their final positions, where they rely on axon-derived NRG1 (Type III) for their survival^71,72^. Here, however, we find that when adult skin is wounded, its axons degenerate and retract into the dermal nerve plexus, thus leaving associated Schwann cells without a supportive niche^73^. We discovered that wound-mobilized epithelial stem cells activate not only GDNF but also NRG1 (Type II), thereby providing the Schwann cells with a surrogate niche to maintain them after injury and to stimulate restoration of the nerve endings in the skin. This coupling ensures that upon wound closure, the neo-epidermis is equipped to sense the environment with the full suite of resident nerve endings found in healthy homeostatic skin.

Our findings are interesting given elegant studies by Ernfors and colleagues in the 1990s on the embryonic emergence of the elaborate sensory complex that surrounds rodent whisker follicles ^74^. In that study, it was learned that the expression and timing of *Gdnf* and *Gfra1* correlates with sensory innervation to these atypically large sensory follicles. The authors also noted that despite their functional importance in early development, both GDNF-family ligands and receptors were downregulated postnatally^74^, which our data on homeostasis corroborate here. Thus, it was particularly intriguing to find that this same ligand-receptor pairing re-emerged in a completely unbiased fashion when we focused on the dynamics of epithelial stem cell interactions during wound repair in adult skin.

In supporting the repurposing of developmental pathways for adult wound repair, it is also notable that the GDNF-GFRA1 circuit has been reported to function in nascent pancreatic innervation and, separately, in kidney ureteric bud migration^41,75^. It is tempting to speculate that during evolution of mammalian skin, GDNF-GFRA1 signaling was appropriated for injury repair, such that both the nerve re-innervation and mesenchymal migration programs could be coupled with re-epithelialization to ensure coordinated regeneration of the organ. This notion is further underscored by the fact that this signaling circuitry is not visible in homeostatic studies, and hence only emerges after injury, when direct interactions between epithelial stem cells and their dynamically changing neighbors come together during repair. The repurposing of this embryonic signaling circuit provides a beautiful mechanism for homeless cells to reform their original niche. Lastly, we identified the same cell types and their respective markers in human wound models, suggesting that this repair mechanism is conserved across mammals. In this regard, our findings could have important implications for improving the healing process in burn engraftments. Indeed, pain sensitivity represents an exigent obstacle in post-operative treatment of burn patients, and our findings here suggest that bolstering GDNF-GFRA1 signaling circuits during engraftments may help to rectify misplaced nerve endings due to failures in wound repair in these patients^76^. As the major conduits of pain sensation are nerve ending nociceptors, it will be interesting in the future to begin to test this hypothesis by assessing whether the GDNF-GFRA1 axis in wound healing fails in cases of algesia^52^.

### Limitations of the study

The use of a *Sox10-CreER* driver results in ablation of *Gfra1* in all neural crest-derived cells, which in the skin is predominantly melanocytes and Schwann cells, but also their respective progenitors. In contrast to human skin, the melanocytes in mouse skin do not reside in the epidermis. Melanocyte stem cells do, however, exist within the hair follicle bulge. Although we demonstrate that mature melanocytes do not express *Gfra1*, based on the data collected we cannot eliminate the possibility of other effects of the targeting of *Gfra1* ablation in Sox10 expressing cells.

In comparing human and mouse GDNF-GFRA1 conservation, the divergent fibroblast GFRA1 wound induction may reflect species-specific differences in wound healing. In particular, the density of hair follicles in mouse is substantially greater and is replaced by eccrine glands in humans. While beyond the scope of this study, subsequent studies could analyze the importance of eccrine glands in partial thickness wounds for similar mechanisms proposed in this study.

Finally, although we’ve unearthed the importance of GFRA1/GDNF signaling in axonal regeneration, we cannot exclude other signaling circuits which might contribute, either across re-innervation after injury or within specific subsets of nerve endings. Additionally, GFRA1 has been reported to act in trans in certain cases^77^, possibly expanding the impact of GDNF-GFRA1 signaling not explored in this manuscript.

## METHODS

### Animals

All animal experiments were performed in the AAALAC-accredited Comparative Bioscience Center at The Rockefeller University. Experiments were in accordance with approved Institutional Animal Care and Use Committee (IACUC) protocols, and in compliance with all national and institutional guidelines for the care and use of laboratory animals. All mice were maintained in specific pathogen free (SPF) rooms in individually ventilated cages with corn cob bedding, nesting material, and food and water *ad libitum*. The light cycle was on a standard 12:12 hour with lights on from 07:00 to 19:00. The temperature of the animal rooms was 20–26 °C, and the humidity of the animal rooms was 30–50%. Experimental procedures were approved and overseen by The Rockefeller University’s IACUC. Animals of both sexes were used, with the exception of uLIPSTIC sequencing experiments. *Sox9-CreER* (C57BL/6J background, Haruhiko Akiyama lab)^78^ was used in this study. uLIPSTIC mice (C57BL/6-*Gt(ROSA)26Sor^tm1(CAG-Thy1,-srta)Vic^*/J, JAX strain#038221) were obtained from the Victora lab at the Rockefeller University and generated as previously reported; *Gfra1fl/fl* mice were obtained from Carlos Ibanez lab at the Karolinska Institute, *Sox10-CreER* (B6;CBA-Tg(Sox10-cre)1Wdr/J , JAX strain #025807) mice crossed with INTACT-GFP (B6;129-*Gt(ROSA)26Sor^tm5(CAG-Sun1/sfGFP)Nat^*/J, JAX strain #021039) were obtained from the Mucida Lab at Rockefeller University. *PDGFRa-CreER* (B6N.Cg-^Tg(PDGFRa-cre/ERT)467Dbe^/J, JAX strain # 018280) was purchased from JAX. Rosa26-LSL-Cas9-EGFP (B6J.129(B6N)-*Gt(ROSA)26Sor^tm1(CAG-cas9*,-EGFP)Fez^*^h^/J, JAX strain #026175) were purchased from JAX and bred in house. R26-EYFP mice (B6.129X1-*Gt(ROSA) 26Sor^tm1(EYFP)Cos^*/J, JAX strain #006148 were purchased from JAX and bred in house.

### uLIPSTIC substrate administration

Biotin-LPETG substrate was purchased from LifeTein (biotin–aminohexanoic acid–LPETG, carboxy-terminal amide, at 95% purity) and resuspended in phosphate-buffered saline (PBS) at 20 mM (stock solutions). Sox9-CreER x uLIPSTIC fl/fl mice were injected intraperitoneally with 100µl of stock solution for six times every 20 minutes, alternating contralateral abdomen sides. Mice were sacrificed bv CO_2_ asphyxiation followed by observation of lack of heart rate after 10 minutes. The skin was harvested 40 minutes after the last injection. uLIPSTIC data acquisition was limited to females. All other experiments utilized both female and male mice.

### Tamoxifen administration

For activating Sox9-CreER (x uLIPSTIC, Rosa26-LSL-YFP), and Sox10-CreER (x Gfra1 fl/fl) mice at second telogen, 50 μg/g body weight of tamoxifen was administered intraperitoneally (i.p.) for 5 consecutive days. Mice were allowed 7 days rest before wounding experiments. For activating Sox9-CreER x LSL-Cas9-EGFP, pups at P8 were topically administered 100 μL 1 mg/mL 4-hydroxytamoxifen (4-OHT) on their back skin for three consecutive days. For activating PDGFRa-CreER x Gfra1 fl/fl, mice at second telogen 50ug/g body weight tamoxifen was administered i.p. concurrent with wounding experiment for three consecutive days in addition to topical application of 4-OHT.

### Partial-thickness wounding

For partial-thickness wounding experiments, wounding was carried out as previously described^15^. Mice were then anesthetized with isoflurane (1% O_2_/3% ISO) and provided preoperative buprenorphine analgesia. Toenails were then clipped to reduce scratching, and back skins were shaved. Remaining hair was then removed using hair removal cream (Veet). Skins were gently stretched between two fingers, and a Dremel tool with a polishing wheel was used to generate abrasions by polishing the skin laterally (100 series rotary tool and 520 polishing wheel from Dremel Inc). Mice were allowed to recover in clean prewarmed cages and monitored until within normal limits before returning to animal room. Secondary analgesia was provided and continued as needed for 72 hours. Animals were monitored daily until end point.

### *In utero* lentiviral delivery

To identify efficient CRISPR small guide RNAs (sgRNA) against mouse *Gdnf* and *Nrg1*, we used the VBC-score tool synthesized oligonucleotides targeting exon 2 or exon 1 with BsmBI restriction sites at 5’ and 3’, respectively^79^. Oligonucleotides were subcloned into a custom vector containing mScarlet reporter. High-titer lentivirus was prepared as previously described and E9.5 embryos were infected with lentiviruses delivered by ultrasound-guided microinjection into the amniotic sac as previously described^51^.

### Tissue harvesting

Wounds were excised precisely around wound margins with forceps and placed (epidermis up) onto collagenase type 1 (Invitrogen 4mg/ml) in HBSS (Gibco) for 1 hour at 37°C with horizontal agitation. After one hour, tissue was pinned with forceps and supernatant was collected into a 50 mL conical tube on ice. Tissue was washed twice with PBS, and 10 mL Trypsin EDTA (Gibco, 0.25% in PBS) was added while the tissue remained epidermis side up and put back into 37°C with horizontal agitation. Collagenase supernatant was spun down at 1500 RPM for 5 min at 4°C and resuspended in 1 mL FACS Buffer (4% FBS in PBS). The remaining tissue digestion in Trypsin was quenched with FACS buffer after 20 minutes and tissue was minced by pinning tissue with a microscope slide and scraping with a scalpel and pooled into the same 50 mL conical with the previous collagenase supernatant. Dishes were washed 2x with FACS Buffer and collected. Total collection was shaken vigorously before being sequentially filtered through a 70 μm and 40 μm strainer. The resulting pellet was resuspended in 200 μL RBC lysis buffer 10X (BioLegend) diluted in water, and set on ice for 5 minutes. Sample was spun down again at 1500 RPM for 5 min at 4°C and resuspended in FACS Buffer for staining. To stain dead cells, samples were incubated with DAPI (0.2 μg/ml) right before acquisition/sorting. Alternatively, for fixed samples, cells were stained with the Fixable Viability Dye (ThermoFisher Scientific, 1:1000) for 15 minutes at 4°C prior to fixation. The following antibodies were used for flow cytometry staining in mouse studies: PDGFRa-APC (1:200, BioLegend), Pdpn-PerCP-Cy5.5 (1:200, BioLegend), EPCAM-FITC (1:200, BioLegend), CD45-PeCy7 (1:200, BioLegend), CD45-AF700 (1:200, BioLegend), CD45-BV421 (1:200, BioLegend), CD117-PeCy7 (1:200, BioLegend), S100B-AF488 (1:500, ProteinTech), CD31-PeCy7 (1:200, BioLegend), Biotin-PE (1:150, Miltenyi), GFRA1-AF680 (1:200, Santa Cruz Biosciences), GFRA1-PE (1:200, R&D). For human flow cytometry studies, the following antibodies were used: hGFRA1 (1:150, R&D), Donkey AF647 anti-Goat secondary (1:750, Life Technologies), S100B-AF488 (1:500, ProteinTech), ITGA6-BV510 (1:200, BioLegend), hPDGFRa (1:200, BioLegend), Donkey AF-RRX anti-Rat secondary (1:750, Life Technologies). When necessary, for staining of intracellular targets, cells were fixed with Fixation/Permeabilization solution (eBioscience™ Foxp3 / Transcription Factor Staining Buffer Set) for 30 minutes at 4°C. Cells were then incubated with antibodies for intracellular targets diluted in Permeabilization buffer (from the same kit as above) for 30 minutes at 4°C. For cell isolations, cells were sorted on a BD FACSAria Cell Sorter with a 100 μm nozzle.

### 10X Single cell RNA sequencing

Cell suspension from uLIPSTIC mice back skin was stained with fluorescent antibodies and with HTO-streptavidin for detection of the uLIPSTIC signal (streptavidin-PE TotalSeq-C0961 barcoded antibody, BioLegend, 1:1000). To allow for multiplexing of samples, each timepoint was independently stained with TotalSeq-B anti-mouse Hashtag antibodies (B0301, B0302, B0303, B0304, B0305) (1:75, BioLegend). Biotin positive and negative cells were sorted into separate eppendorf tubes and mixed together to make 1:1 ratios per timepoint. Cells were centrifuged and resuspended in approximately 50 μl of PBS. Cells were counted for viability before being submitted for library preparation with 10X Single cell Chromium system (5’ 10x scRNAseq + TotalSeq C feature barcode) according to manufacturer’s instructions (Genomics Core of Rockefeller University). The library was then sequenced on an Illumina Novaseq SP flowcell.

### Bioinformatic analysis of 10X scRNA seq

The scRNA-seq fastq files were processed using the ‘multi’ function from Cell Ranger (10X Genomics, Cell Ranger, version 7.1.0) to deconvolute Hashtag oligos. Reads were aligned to the mm10 mouse genome, filtered, assigned to cells/barcodes, and mapped to genes. Counting matrices with cell counts per gene were generated with Cell Ranger and read into customized Python ScanPy code (v. 1.9.3). A gene had to be in at least 10 cells to be included, and a cell required at least 200 genes. Doublets were identified and removed with the Scrublet package. Cells with greater than 10% of reads from mitochondrial genes were also removed from further analysis. Using the ScanPy package, the data for each sample were normalized, selecting out the 2500 most highly variable genes, and scaled using the standard Scanpy commands. Further quality control was then performed on the integrated object. To deconvolve timepoint Hashtags, a custom script binned each cell on its probability of assignment to a specific barcode. Assignments with uncertainty greater than 5% were discarded.

### Tissue collection and sectioning

For immunofluorescence analysis, wounded and unwounded back skin was previously shaved. After euthanization with lethal CO_2_, skin was dissected and stretched onto Whatman paper for structural stability and fixed in 1% or 4% paraformaldehyde (PFA) for either 20 min (4% PFA) or 2 hours (1 % PFA) at room temperature. Following fixation, tissue was washed at least three times with PBS and left in 30% sucrose overnight at 4°C. The next day tissue was embedded in OCT medium (VWR), frozen with liquid nitrogen, and stored at -80C. Tissue blocks were allowed 30min to come to -20°C prior to sectioning on a Leica cryostat. Sections at 14 μm were taken for most tissue with the exception of samples staining TUJ1 and S100B which were sectioned at 50 μm and mounted onto SuperFrost Plus slides.

### Acquisition and processing of human skin tissue

Human skin tissue from burn patients were obtained in the operating room during medically-indicated surgical interventions, as per standard of care, following Institutional Review Board-approved protocols at Weill Cornell Medicine (IRB #24-08027804). Informed consent was obtained from all patients and no protected health or identifying patient information was provided to the laboratory-based research team. Skin tissue (<500 mm3) and skin punch biopsies (<3 mm) taken from the operating room were placed in cold phosphate-buffered saline, coded and transferred to The Rockefeller University for analysis (Rockefeller IRB #EFU-0529). Skin tissue was prepared for flow cytometry and whole mount imaging as mentioned above.

### Immunofluorescence

Tissue was allowed to come to room temperature for 2 hours prior to mounting into chamber slides. Within the chamber, slides were washed in PBS three times for 5 min each. After washing, samples were blocked in blocking buffer (5% donkey serum, 2.5% fish gelatin, 1% BSA, 0.3% Triton in PBS) for 1 hour at room temperature. Primary antibodies were incubated overnight at 4 °C. Afterwards, samples were washed for 5 min in PBS (three times) at room temperature, and secondary antibodies were incubated together with DAPI (to label nuclei) for 2 hours at room temperature. Following three final PBS washes of 5 min each, samples were mounted in Prolong Diamond Antifade Mountant (Invitrogen) for imaging. Images were acquired on a Zeiss Axioplan2 using a Plan-Apochromat ×20/0.8 air objective, and whole mount images were acquired on an Andor Dragonfly inverted spinning disk confocal system using the 63x objective. The following primary antibodies were used: GFRA1 (goat, 1:150, R&D), green fluorescent protein (GFP) (chicken, 1:2000, Abcam), K14 (chicken, 1:1000, Abcam), K14 (rabbit, 1:1000, Fuchs Laboratory), PDGFRa (rat, 1:200, Thermofisher), GFRA1 (goat, 1:150, R&D), GDNF (goat, 1:150, R&D), NRG1 (goat, 1:150, R&D), S100B (rabbit, 1:500, ProteinTech), TUBB3 (rabbit, 1:1000, BioLegend), ITGA5 (rat, 1:250, BioLegend), TNC (rabbit, 1:250, Abcam). For whole mount studies, the following antibodies were used: green fluorescent protein (GFP) (chicken, 1:500, Abcam), PDGFRa (rat, 1:50, Thermofisher), NGFR (mouse, 1:50, BioLegend). Whole mount samples were harvested and fixed in 4% PFA for 20 minutes, washed in PBS 3x, and permeabilized in 0.3% Triton for 1 day. Afterwards sample was incubated in primary antibody for 2 days, washed in PBS, and incubated in secondary antibody for 2 more days at 4 °C. Finally, sample was incubated in RapiClear (Sunjin labs) for 1 day at room temperature.

### Immunofluorescence image analysis

Statistical analyses were performed in Python using custom code using unpaired two-tailed Student’s t-test assuming equal variance and Gaussian distribution. Images were analyzed using both Fiji and Imaris. For all images, at least three fields of view were acquired, averaged and reported as per-mouse measurements, and all images were analyzed as max-projections. To quantify re-epithelialization, the line segment tool in Fiji was used to find the ratio of the K14 along the wound bed versus the length of the wound bed per image. To quantify S100B to epidermal-dermal border ratio, using the line segment tool in Fiji, the ratio of the length of the neo-epidermis to S100B along the length of the neo-epidermis provided the occupancy of S100B. To quantify neo-epidermal TUJ1 volume, in Imaris the volume feature was used to render the TUJ1 signal. In the same sample, the freehand tool was used to demarcate the from K14 signal. The ratio of the overlapping TUJ1 and K14 volumes was used to normalize the TUJ1 volume. The ratio of the volumes was used to arrive at the normalized TUJ1 volume per sample. Investigators were not blinded to the genotypes of PDGFRa-cKO and Sox10-cKO mice. However, wounding studies on *in utero* transduced mice were blinded due to unknown distribution of Cre+ allele per litter.

## Artificial Intelligence tools

Claude (Anthropic, Sonnet) was used in modifying bioinformatics Python code and generating scRNA-seq sequencing plots. All outputs from the code were reviewed and verified by the authors.

## Data and code availability

Raw single cell sequencing data generated in this study (PRJNA1568870) has been deposited and processed data is available on GEO (GSE358193). Processed data and custom code for scRNA-seq will be deposited upon publication in GitHub.

## Author Contributions

A.R.B., E.F. conceived the study and wrote the manuscript. J.G.C. led acquisition of human samples, along with clinical assistance from M.A., C-H.S.C., M.L.S., D.L., C.S., G.N., K.S., L.B., K.E.H., and P.H.C. R.B. and E.A.N.T. assisted with sample preparation and image analysis. S.M.P. and A.G. assisted with flow cytometry scRNA sequencing experiments. J.S.S.N. provided conceptual input, previously collected data, and feedback. H.K., M.K., and R.N.F. assisted with human sample imaging and preparation. A.R.B. performed all other experiments and conducted relevant analyses in collaboration with all authors. All authors provided input and feedback on the manuscript.

## Acknowledgments

We thank the Rockefeller Flow Cytometry Core (FCC) and Genomics Core for their technical support in sorting cells, maintaining flow cytometry instruments, and preparing libraries for RNA sequencing experiments. L. Polak, L. Ayala, I. Crawley, T. Omelchenko for mouse assistance, colony maintenance, and technical support with *in utero* lentiviral injections. Rockefeller Comparative Biosciences Center for mouse care in accordance with National Institutes of Health (NIH) guidelines. J. Gallagher for clinical assistance in performing surgery to acquire human biopsies. We also thank Y. Lavin, W. Song, F. Rodrigues, M. Abdusselamoglu, M. Azkanaz, J. Almargo, and C. Xu, for many discussions and feedback, all Fuchs lab members for their constant feedback and support during the project. C. Ibanez for the generous gift of the *Gfra1* fl/fl mice, and B. Aydin for the generous gift of the *Sox10-CreER; Intact-GFP* mice. A.R.B. and A.G. were supported by the Damon Runyon Foundation Postdoctoral fellowships (DRG-2448-21 and DRG-2409-20, respectively). A.R.B. and J.G.C. are currently supported by the HHMI Hanna Gray Fellowship (GT15988 and GT17744, respectively). S.M.P. was the recipient of the Nicholson Postdoctoral Fellowship, the CRI/Carson Postdoctoral Fellowship (CRI4498), and the NIH/NIAMS K99/R00 Pathway to Independence Award (5K99AR084573-01). R.B. is a McNulty and Yalow Scholar and is supported by program funds. E.A.N.T. is supported by the NIH Predoctoral Individual National Research Service Awards (NRSA) (F31-AR085502). E.F. is an HHMI Investigator. H.K. and J.S.S.N. were supported by a Medical Scientist Training Program grant T32GM152349 from the National Institute of General Medical Sciences of the National Institutes of Health to the Weill Cornell/Rockefeller/Sloan Kettering Tri-Institutional MD-PhD Program. This research was supported by grants to E.F. from NIH R37-27883, NIH R01-050452.

## SUPPLEMENTAL FIGURES

**Figure S1:**
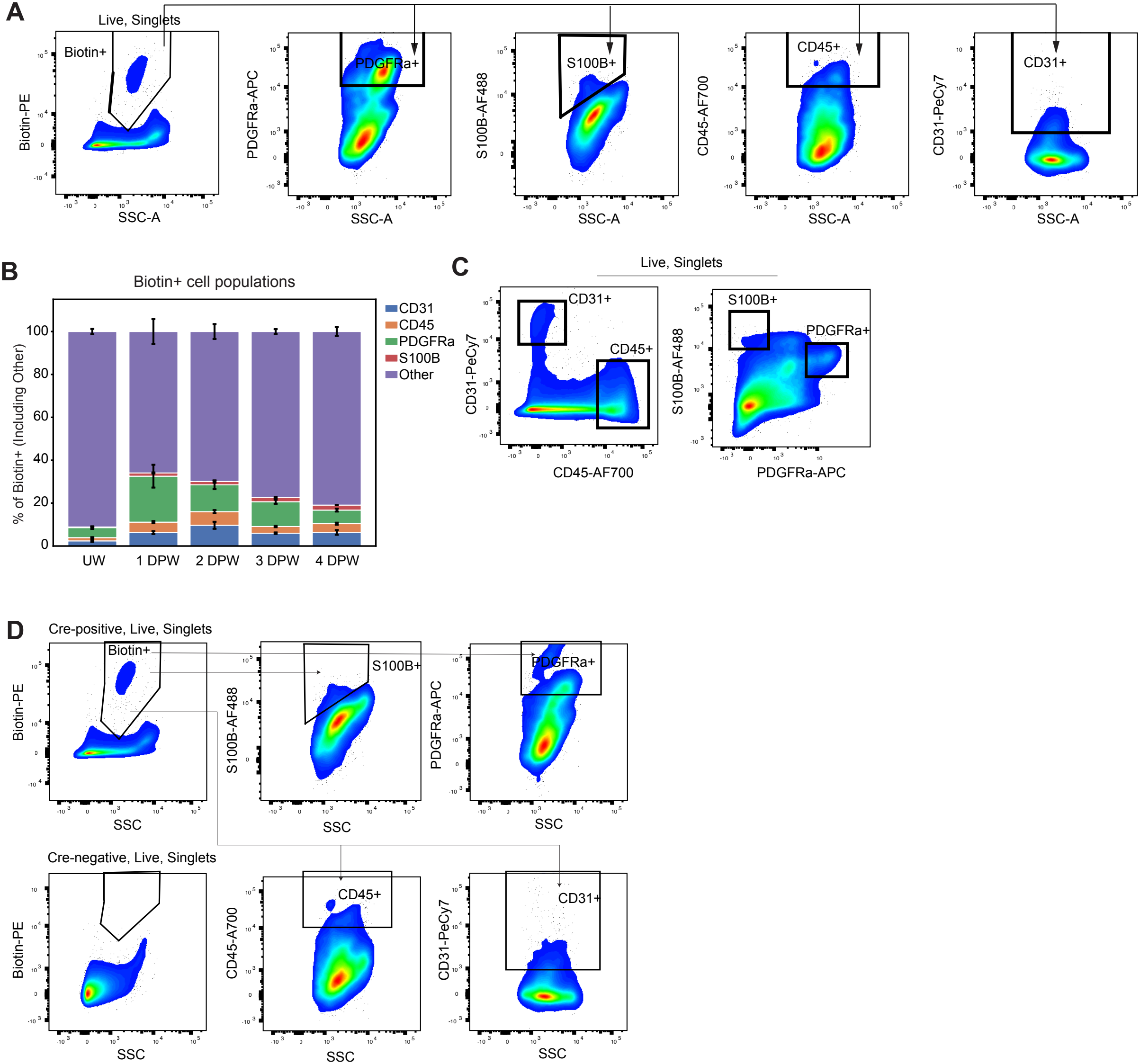
(A) Gating schematic for identifying subpopulations within the Biotin+ fraction. (B) Raw proportions of Biotin+ from flow cytometry. Other fraction includes all cells without explicit markers. (C) Gating strategy for identifying endothelial (CD31+), immune (CD45+), Neural Crest-derived (S100B+), and mesenchymal (PDGFRa+) cells. N=3 mice per timepoint. Representative FACS plots shown. Error bars represent standard error of the mean.

**Figure S2:**
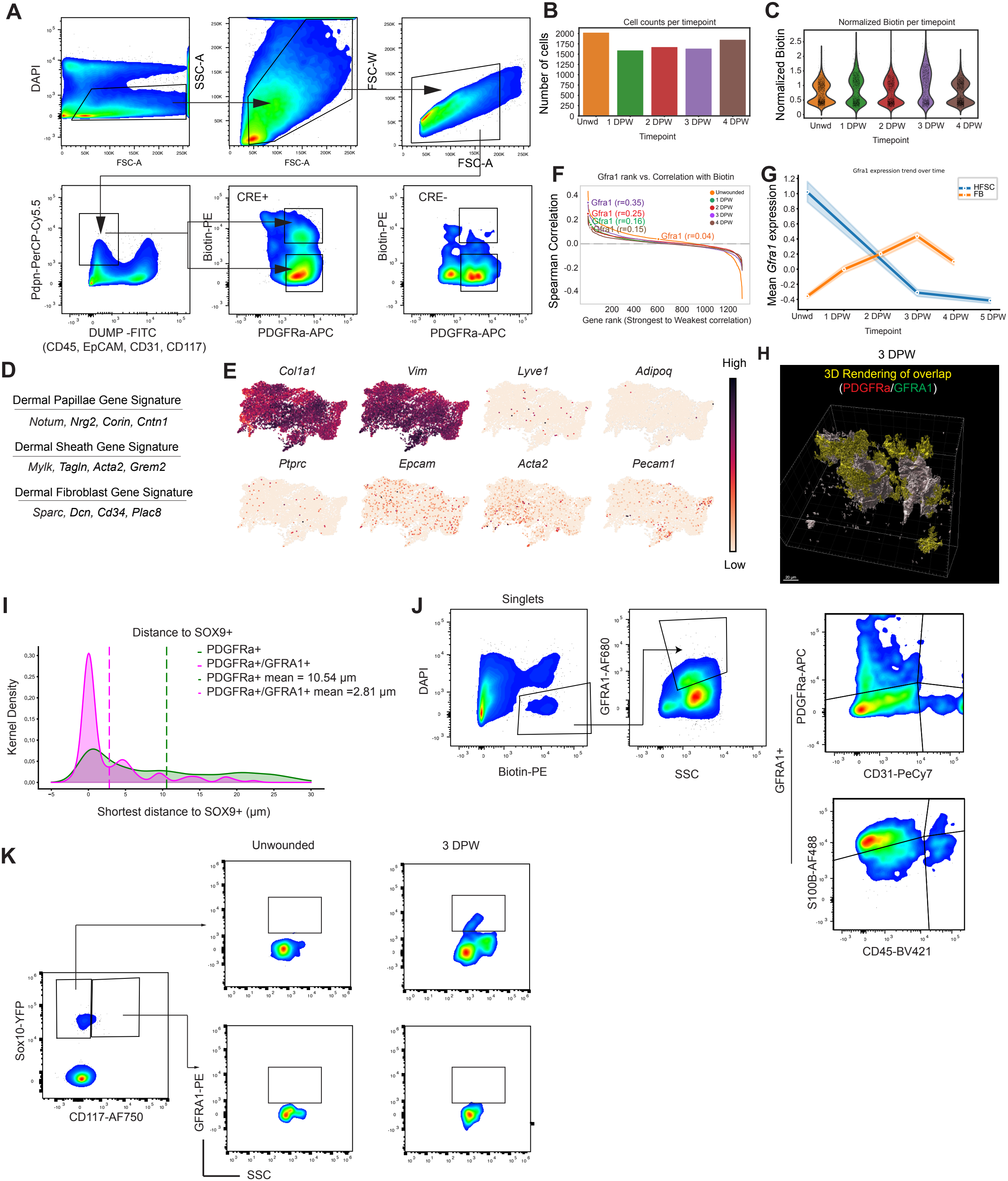
(A) Gating strategy for isolating Biotin+/PDGFRa+ cells for single cell RNA sequencing (scRNA-seq). (B) After quality control, the distribution of cells per time point that proceeded to downstream analysis. (C) Violin plots of the Biotin signal confirming an approximately 1:1 ratio of Biotin+ to Biotin-negative cells per timepoint, as designed. (D) Gene composition used for Dermal Papillae, Dermal Sheath, and Dermal Fibroblast gene signatures. (E) Cell type marker expression over collected data suggesting high fidelity capture of mesenchymal cells. (F) Gene ranking correlation with normalized contact as a function of time point with GFRA1 highlighted and its corresponding Spearman Correlation Coefficient. (G) Merged scRNA-seq datasets of SOX9+ hair follicle stem cells and PDGFRa+ fibroblasts plotting expression of *Gfra1* over time. Shaded regions represent 95% confidence intervals. (H) 3D rendering of overlapping PDGFRa+ and GFRA1+ cells (yellow). SOX9+ hair follicles (white). Scale bar= 20 μm. (I) Kernel Density plot of distance of PDGFRa+/GFRA1+ (magenta) and PDGFRa+ (green) cells from SOX9+ cells. (J) Gating strategy to identify SOX10-YFP+ cells that express GFRA1 at homeostasis and upon injury.

**Figure S3:**
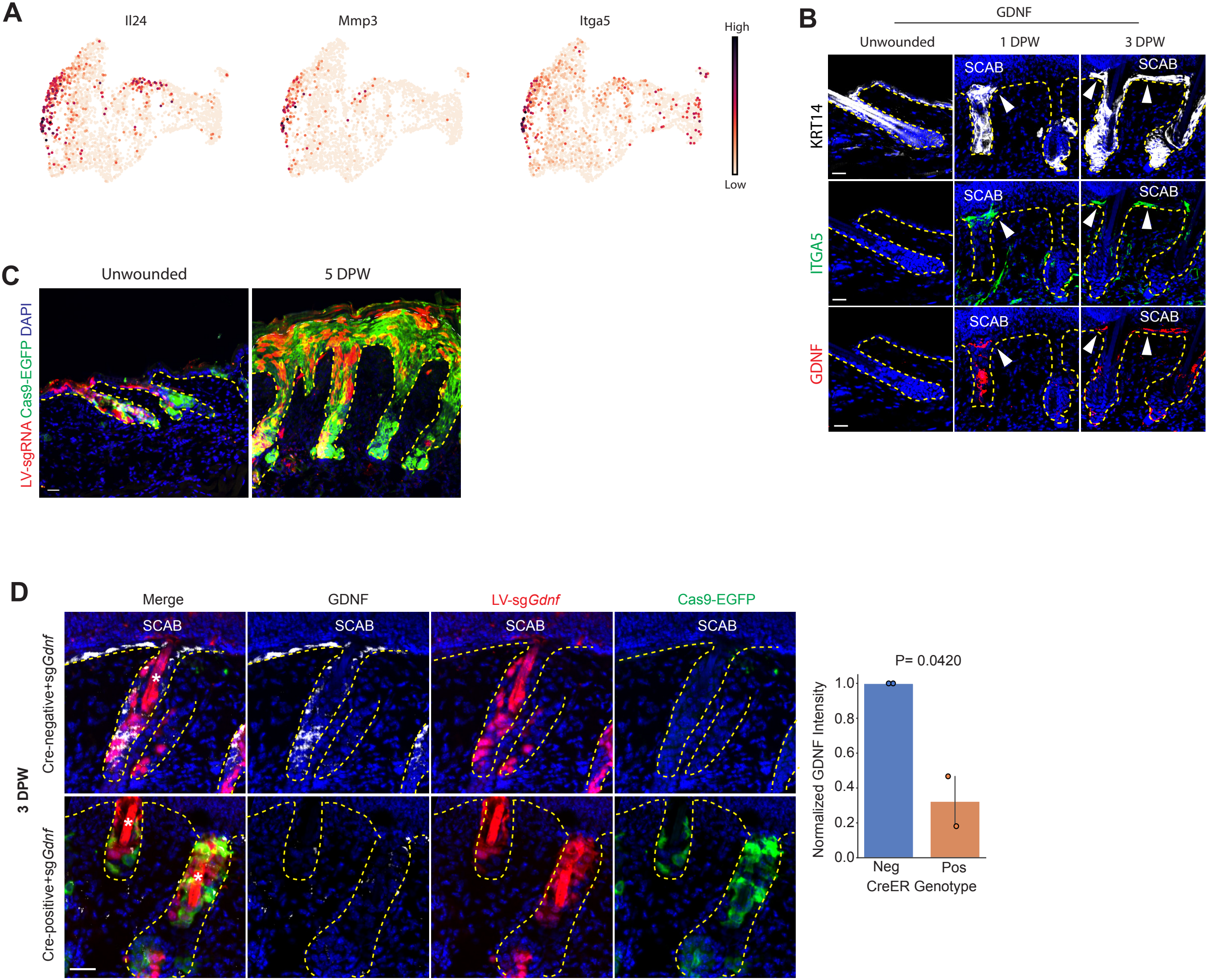
(A) UMAP expression of genes used to constitute Migration Front Score, *Il24*, *Mmp3*, and Integrin α5 (*Itga5*). (B) Immunofluorescence of K14 (white), ITGA5 (green), and GDNF (red), at Unwounded, 1 DPW, and 3 DPW. (C) Representative immunofluorescence of (left) homeostatic first telogen and (right) 5 DPW skin staining for EGFP (green, Cas9-EGFP), mScarlet (red, LV-sgRNA), and DAPI (blue). (D) Representative immunofluorescence images of GDNF expression in sg*Gdnf* samples at 3 DPW. Scale bar= 25 μm. Quantification at right. N=2 mice per genotype. Statistical significance was determined using two-tailed unpaired Student’s t tests.

**Figure S4:**
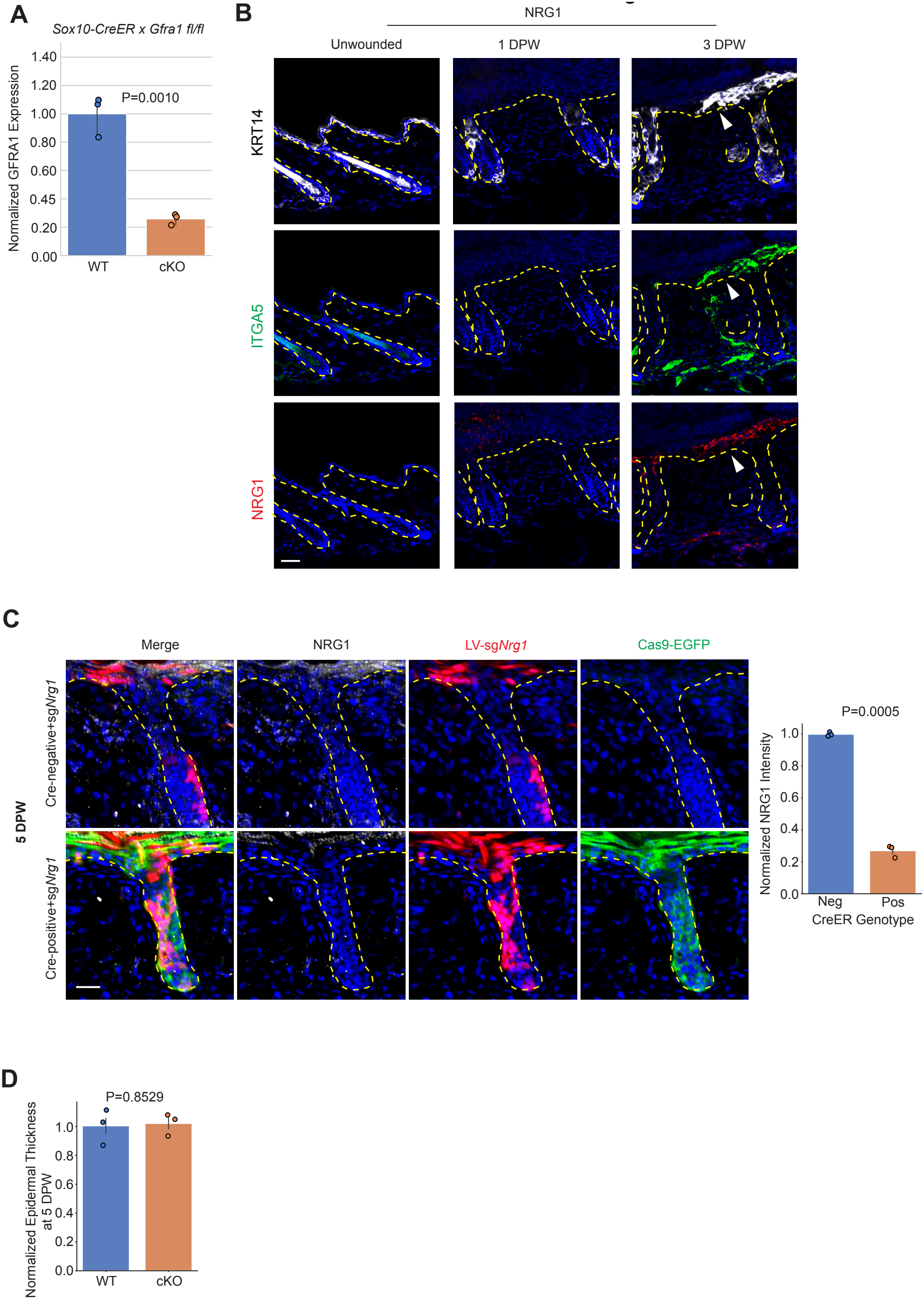
(A) Normalized GFRA1 expression in the control and conditional knockout mice with SOX10-CreER; Gfra1 fl/fl or Gfra1 +/+ genotype. N=3 mice per genotype. (B) Representative immunofluorescence of K14 (white), ITGA5 (green), and NRG1 (red), at Unwounded, 1 DPW, and 3 DPW. (C) Representative immunofluorescence images of NRG1 expression in sg*Nrg1* samples at 5 DPW. Quantification at right. N=3 mice per genotype. (D) Normalized epithelial thickness at 5 DPW in WT versus *Gfra1*^SOX10^-cKO mice. N= 3 mice per genotype. Error bars represent standard error of the mean. Statistical significance was determined using two-tailed unpaired Student’s t tests.

**Figure S5:**
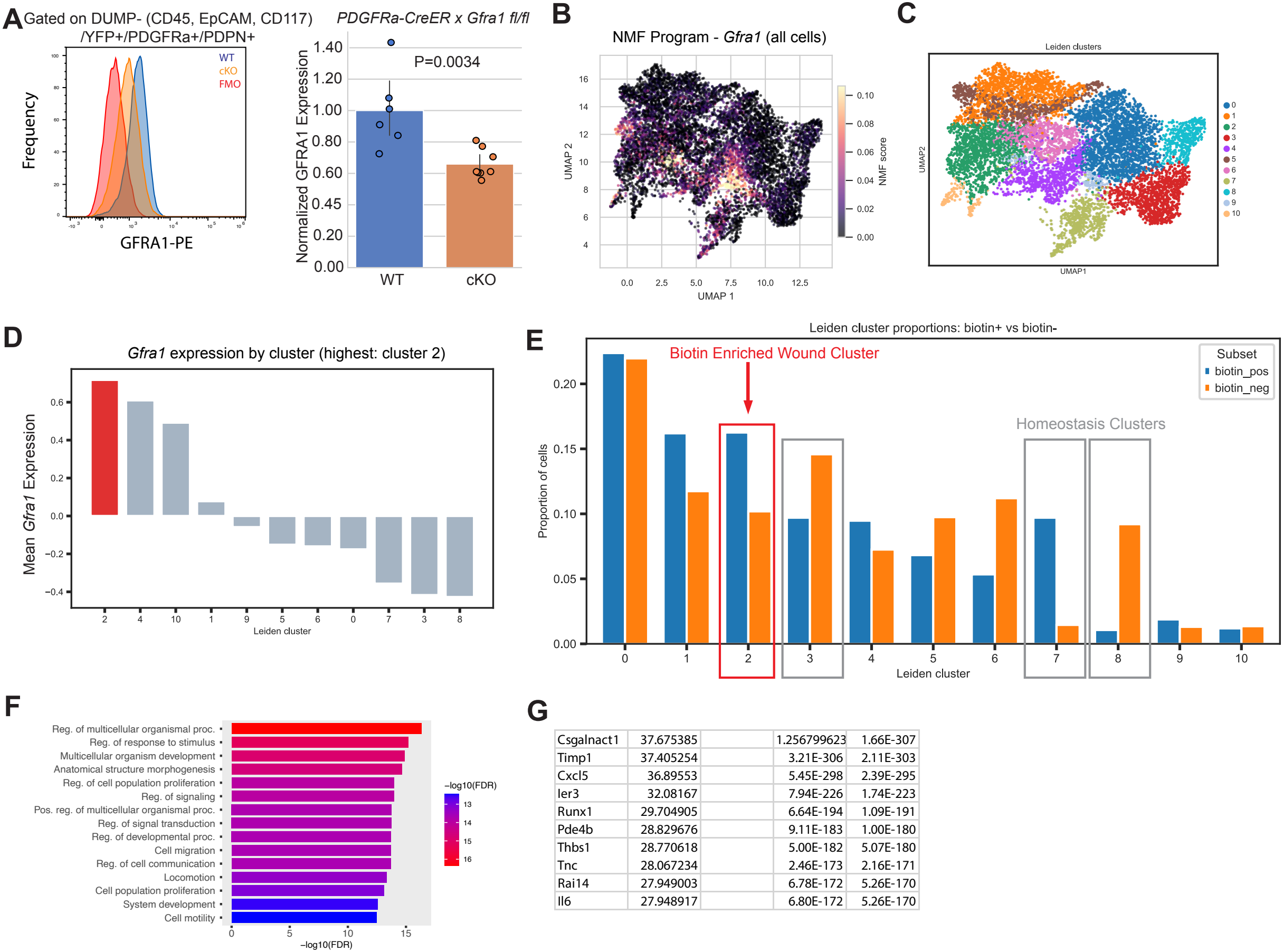
(A) GFRA1 expression gated on YFP+ cells in the WT (blue) and *Gfra1*^PDGFRa^-cKO (orange) mouse lines, with a FMO baseline (red). N=6 mice for WT, n= 7 mice for *Gfra1*^PDGFRa^-cKO. (B) Non-Negative Matrix Factorization of the complete scRNA-seq dataset with the color bar identifying the *Gfra1*-associated program strength. (C) Leiden clustering of contact-landscape fibroblast scRNA dataset shown in Figure 2D. (D) Mean expression of *Gfra1* across all leiden clusters, with the highest cluster (Cluster 2) highlighted in red. (E) Comparing proportion of Biotin+ (contact) to Biotin-negative (non-contact) cells per leiden cluster with Cluster 2 being enriched for biotin and also wound induced (red box). Homeostatic populations are highlighted by grey boxes. (F) Gene-Ontology (GO) term enrichment for Biological Processes on Cluster 2 showing a similar enrichment in cell migration-modifying transcriptome. (G) Top 10 genes enriched in Cluster 2, their enrichment score (column 2), pvalue (column 4), and adj-pvalue (column 5). Error bars represent standard error of the mean.

**Figure S6:**
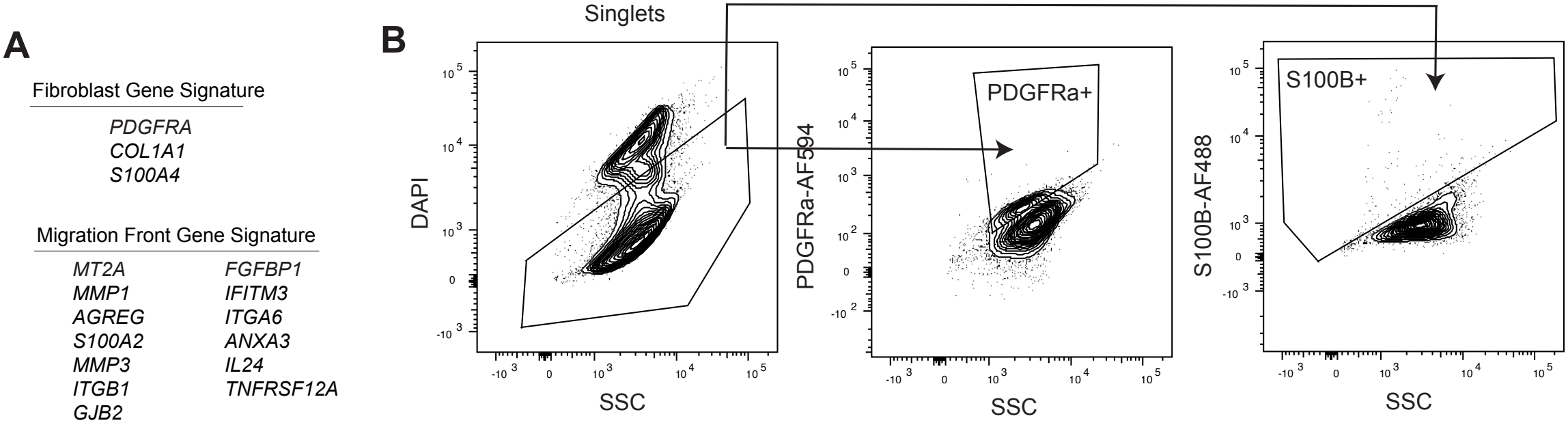
(A) Gene composition used for Migration Front and fibroblast gene signatures. (B) Representative flow cytometry plots of the gating strategy used to produce the plots in Figure 6E.

